# Estimating fitness effects of mutations that evolve in a long-term evolution experiment of HIV-1

**DOI:** 10.64898/2026.12.04.769693

**Authors:** Jenny Dunstan, Sneha Sundar, Ali Movasati, Rongfeng Chen, Christoph Liechti, Kathrin Neumann, Christine Leemann, Karin J. Metzner, Roland R Regoes

## Abstract

Quantitative estimates of fitness, particularly of individual genetic mutations, are crucial to predict the evolutionary dynamics of biological systems. However, estimating fitness effects is challenging as they can be confounded by linkage disequilibrium of mutations on the same genome as well as by clonal interference between competing genotypes. Here we estimated the fitness effects of individual mutations that are observed in a long-term HIV-1 evolution experiment, in which we passaged four evolutionary lines for almost 5 years, or over 1500 generations, and sequenced the populations using a high-throughput method every 10 transfers. Two populations were passaged on one human T-cell line, called MT-2, and the other two on a different line, called MT-4. We used MPL; a method to infer mutational fitness effects that takes into account genetic linkage and clonal interference. We analysed the mutational distribution of fitness effects and found that mutations in non-coding regions are associated with higher fitness effects, as are beneficial mutations that evolved independently in all four lines. We found that the beneficial tail of the distribution of fitness effects is best described by either an exponential or heavy-tailed distribution, depending on the cell culture conditions, suggesting a better adaptation of the virus in the MT-2 cell line. We then combined the mutational fitness estimates to predict population fitness over time and found continual adaptation in all evolutionary lines. We compared these predictions to the results of competition assays against the ancestor virus population with which we determined the viral population fitness every 100 transfers. We found a good agreement with experimental results, and in two of the evolutionary lines, this agreement diminishes when we do not account for linkage. This is possibly due to increased genetic drift; a hypothesis supported by simulations of an evolution experiment. Overall, we show that mutational fitness effects can be inferred from high-throughput sequencing data, allowing for the prediction of population fitness over many generations.

## Introduction

Being able to predict evolutionary dynamics of viruses is crucial in a wide range of theoretical, clinical and epidemiological applications (Wortel et al. 2023). In particular, being able to identify specific genetic mutations and their associated fitness effects for the virus allows mechanisms and drivers of evolution and adaptation to be explored. This includes the repeatability of adaptation in a long-term evolution experiment (Lenski et al. 1991; Barrick et al. 2009; Lenski 2017), how the distribution of fitness effects affects the dynamics of adaptation (Desai and Fisher 2007; Good et al. 2012; Rindler et al. 2021; Das and Krug 2022), including in different environments (Morley and Turner 2017; Shimagaki et al. 2025) and the maintenance and competition of genetic variation (Gerrish and Lenski 1998). Long-term evolution experiments are particularly informative (Stroud and Ratcliff 2025). Clinical applications include detecting drug resistance mutations, particularly to inform HIV-1 anti-retroviral drug treatment (Wensing et al. 2022) as well as predicting the evolution of cancer mutations (Landau et al. 2013). Epidemiological applications include predicting future dominant strains for vaccine development (Luksza and Lässig 2014) as well as informing prevention and control measures during epidemics (Lee et al. 2025).

The inference of fitness effects of specific mutations can be complicated by many processes that obscure the effect of selection. This includes stochasticity caused by genetic drift (Cheng et al. 2025), processes concerning the genomic background that the mutation appears on such as linkage disequilibrium (Illingworth and Mustonen 2011; Sohail et al. 2021), competition with other individuals in the population, called clonal interference (Gerrish and Lenski 1998), as well as effects of the wider environment in which the mutation appears (Bank et al. 2014). These complexities are pervasive in real systems (Pandit and de Boer 2014) and require careful consideration in order to accurately infer fitness effects of genetic mutations.

The long-term evolution experiment (LTEE) of HIV-1 (Bertels et al. 2019; Bons et al. 2020; Movasati et al. 2026) is the longest running evolution experiment of HIV-1 *in vitro*, and allows the adaptation and evolution of HIV-1 to be studied in exceptional detail. High-throughput longitudinal sequencing data of four independent evolutionary lines is available from 5 years of the experiment, consisting of 510 transfers and over 1500 generations. Two of the evolutionary lines were passaged on one standard T-cell line, called MT2 cells, and the other two lines were passaged on a different T-cell line, called MT4 cells. We identified and traced the frequencies of 4092 distinct mutations across the four evolutionary lines that reached a frequency of at least 5% during the experiment. Mutations continually emerged in all 9 genes of the HIV-1 genome as well as in non-coding regions. We also observed extensive parallel evolution across the independent lines as well as a continual increase in population fitness.

Here, we applied the marginal path likelihood (MPL) method (Sohail et al. 2021) to estimate the fitness effects of individual mutations from the genetic time series data of the HIV-1 LTEE. The MPL method is a computationally efficient method that incorporates some linkage information in order to partly overcome the issues of linkage disequilibrium and clonal interference. The linkage information is included in the model through the covariance of pairs of mutations along the genome. We estimated this covariance matrix from single-mutant frequencies (Li and Barton 2023), since we only have short-read sequencing data. In this way, we produced a table of all 4092 observed HIV-1 mutations and their estimated selection coefficients during the LTEE.

The fitness estimates allow us to investigate the overall distribution of fitness effects (Eyre-Walker and Keightley 2007) and the adaptation of HIV-1 *in vitro*. We characterise the beneficial tail of the distribution in each evolutionary line and investigated factors that could be associated with higher fitness effects. We then combined individual mutation fitness estimates into population fitness estimates, to compare with dual infection/competition assays and found a good agreement. This suggests the applicability of the MPL method to understanding the evolution of viral populations hence informing clinical and epidemiological choices.

## Results

### Longitudinal short-read high-throughput sequencing data allows for the estimation of fitness effects of individual HIV-1 mutations

To investigate the adaptation of HIV-1 in different environments, we carried out a long-term evolution experiment (LTEE) of HIV-1 (Bertels et al. 2019; Bons et al. 2020; Movasati et al. 2026), by passaging four independent viral lineages (numbered 13, 14, 15 and 16) on two different human derived T-cell lines (lines 13 and 14 on MT2 T cells, and lines 14 and 15 on MT4 T-cells). The viruses were transferred to fresh cell cultures twice a week and the populations were sequenced every 10 transfers using next-generation Illumina sequencing. The experiment lasted 510 transfers in total, which corresponds to over 1500 generations, or almost 5 years. The same, almost homogenous, ancestor population was used to initiate all four lines (Methods; HIV-1 LTEE, SI1: ancestor population).

We traced the frequency of all 4092 mutations that were observed to reach a frequency of at least 5% during the experiment, which occurred throughout the genome (SI2: mutation positions). We estimated the individual fitness of all mutations using a computationally efficient method called marginal path likelihood, MPL (Sohail et al. 2021). MPL is able to accurately estimate fitness from genetic time series data, while considering effects of genetic linkage and clonal interference (Methods; MPL method). We first pre-processed the sequencing data by removing sequencing artifacts and applying both a frequency and length threshold to the mutation frequency trajectories (Methods; Data pre-processing). We included short insertion and deletion mutations that are observed in the sequencing data (Methods; including insertions and deletions in MPL). For the MPL method, we used mutation rates measured in vivo (Zanini et al. 2016) and estimated mutation covariances from the short-read sequencing data (Li and Barton 2023) (Methods; estimating the covariance matrix). All observed mutations and their inferred fitness effects are supplied in a table (Data; mutation table), with other relevant information such as the gene and amino acid mutation (column headers are explained in a table, SI3; mutation table columns).

Figure 1A shows the frequency trajectory of all mutations in each evolutionary line, with each trajectory coloured according to its inferred fitness. As observed previously, mutations in MT2 lines have more stochastic trajectories, due to the smaller effective population size in these lines (Bons et al. 2020; Movasati et al. 2026). The fitness estimates are robust to sequencing depth as decreasing the frequency or length thresholds simply adds more mutations that are inferred to be approximately neutral (SI4; sequencing depth). Some trajectories drop from a high frequency to zero very quickly and are typically associated with a drop in coverage (SI5; coverage) (Methods; including insertions and deletions in MPL).

**Figure 1:**
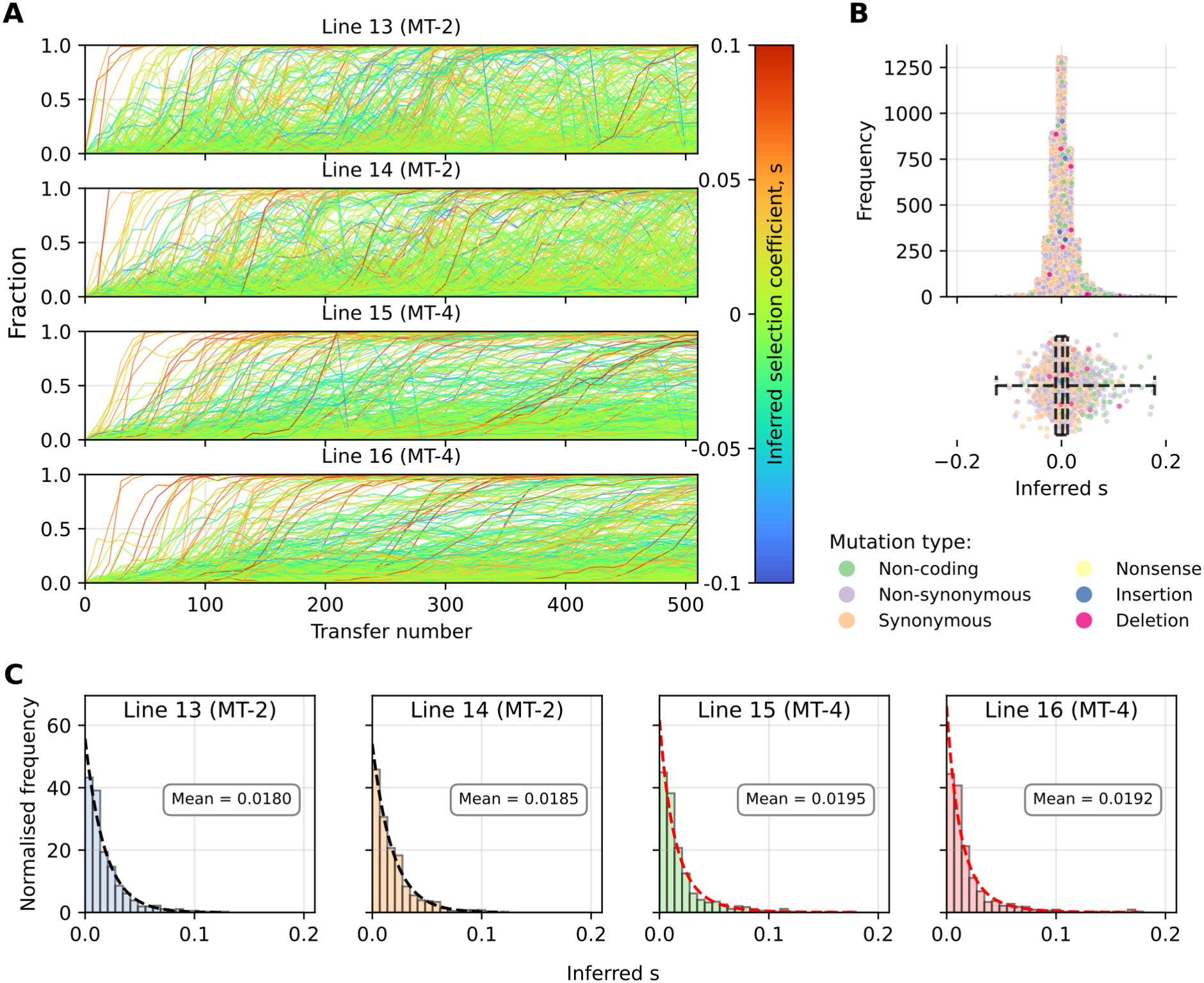
High throughput fitness estimation of HIV-1 mutations from a long-term evolution experiment. **A)** Frequency trajectories of all mutations observed in each of the four independent lines of the HIV-1 long-term evolution experiment over 510 transfers. The colour of each trajectory corresponds to the inferred selection coefficient of that mutation. **B)** Combined distribution of fitness effects (DFE) for all mutations across all four lines, as well as a box plot of the same distribution. The colour of each point corresponds to the mutation type. **C)** The beneficial tail of the DFE of each evolutionary line, defined by *s* > 0, is shown as a histogram, with the mean selection coefficient annotated. The null hypothesis of an exponential model is accepted for lines 13 and 14 (p-values = 0.60, 0.64), and the best fit line is plotted with a black dashed line. For lines 15 and 16, the exponential model was rejected for a generalised Pareto model with a positive parameter (a heavy-tailed distribution) (p-values < 0.001), and the best fit line is plotted with a red dashed line. The robustness of these results was confirmed by performing 1000 bootstrapping tests in which the exponential distribution was accepted in 95.6% and 95.5% of tests for the MT2 lines, and the heavy-tailed distribution was accepted in 96.4% and 99.7% of tests for the MT4 lines.

These mutational fitness estimates allow us to investigate the distribution of fitness effects (DFE) (Figure 1B). The shape is influenced by the Gaussian prior used (Methods; MPL method) which has also been observed in other studies (Zeng et al. 2024; Cheng et al. 2025). Here, the DFE is skewed slightly to positive selection coefficients unlike DFEs measured for randomly generated mutations (Eyre-Walker and Keightley 2007). This could be partially due to the bias of focusing on mutations with frequencies that are increasing, at least initially. Most mutations are inferred to be approximately neutral as their frequency trajectories don’t reach high values. The whole DFEs of individual lines are not significantly different from each other (SI6; DFEs of individual lines).

As the dynamics of adaptive evolution are mostly driven by beneficial mutations (Desai and Fisher 2007; Good et al. 2012; Das and Krug 2022), we characterise the beneficial tail of the DFE in each evolutionary line (Methods; classification of the distribution of the beneficial tail). We find that in the MT2 lines, the tail is not significantly different from an exponential distribution (p-values = 0.60, 0.64), but in the MT4 lines, a heavy-tailed distribution fits significantly better than the exponential distribution (p-values < 0.001) (Figure 1C). This might suggest that the HIV-1 population is closer to a fitness optimum in the MT2 lines than in the MT4 lines.

### Higher beneficial selection coefficients found in non-coding regions and associated with highly parallel mutations

We investigated factors that could be associated with the estimated fitness effect of each mutation, such as the evolutionary line, T-cell environment, parallelism, and mutation type. We used a range of statistical tests including likelihood ratio tests, general linear models (GLMs) and non-parametric tests (Methods; Statistical tests) to look at both the beneficial tail and the whole distribution.

We found that mutations in non-coding regions are associated with higher estimated fitness effects (Figure 2A-C). For the beneficial tail, both a GLM and non-parametric test showed that non-coding mutations are associated with higher fitness effects than all other mutation types (p-values < 0.001) except deletions, which had no significant differences. Likelihood ratio tests from fitting a generalised pareto distibution showed that the fitness effects of non-coding beneficial mutations were 94% higher in comparison to non-synonymous mutations (mean of 0.033 (0.036) for non-coding mutations compared to 0.017 (0.019) for non-synonymous mutations in the MT2 (MT4) lines). Looking at the whole distribution, we found that non-coding mutations are significantly more likely to be beneficial than other mutation types and have higher effect sizes (ANOVA test and non-parametric test, SI7: non-coding mutations). For HIV-1, non-coding regions are important for the viral transcription regulation and viral packaging (Frankel and Young 1998; Kuzembayeva et al. 2014; Ramirez et al. 2023).

**Figure 2:**
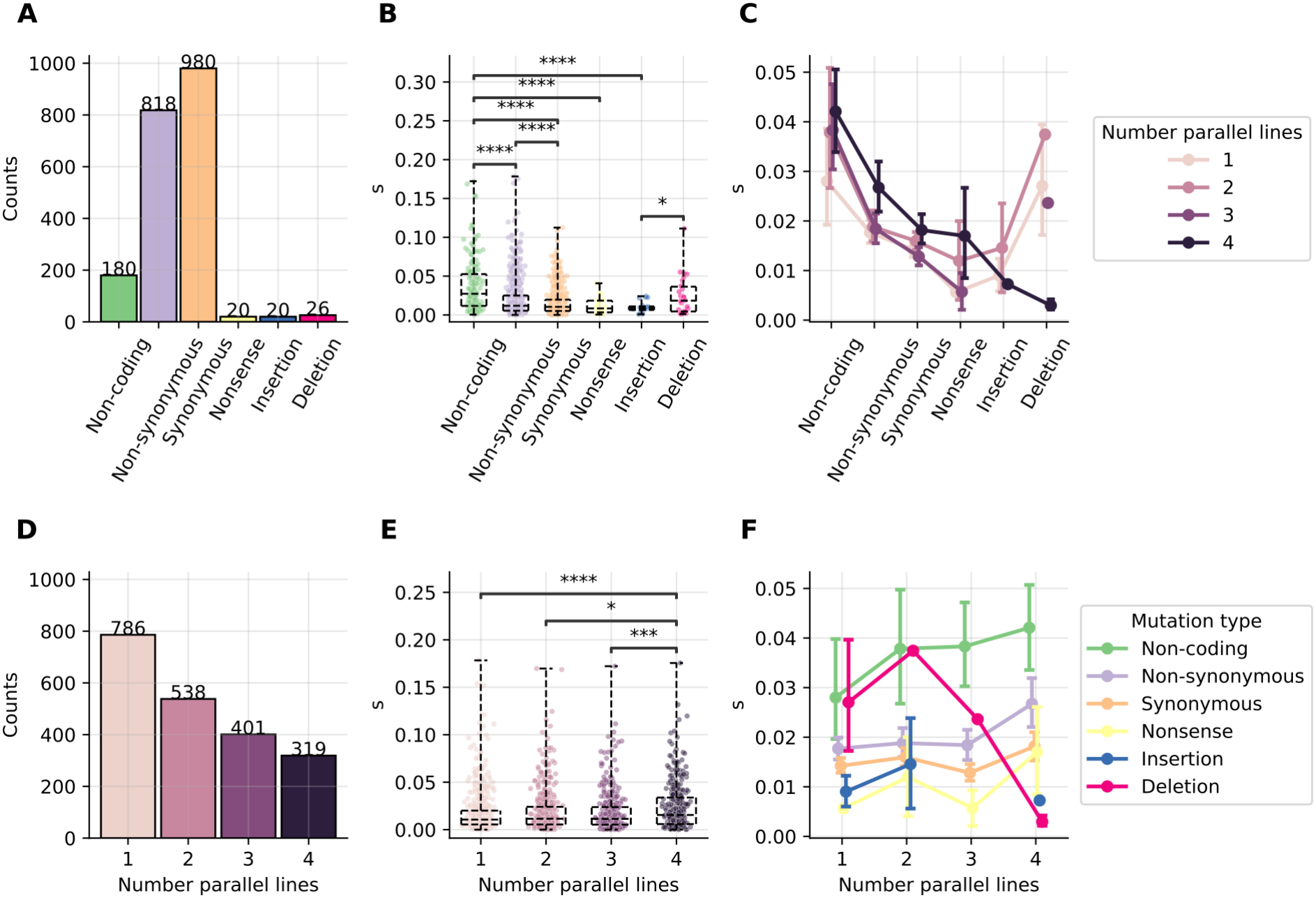
Higher beneficial selection coefficients found in non-coding regions and are associated with mutations that evolve in parallel in all four evolutionary lines. All observed mutations during the LTEE that are infered to be beneficial (*s* > 0) by the MPL method are classified by their cell type (MT2 or MT4), line number, mutation type (non-coding, synonymous, non-synonymous, insertion, deletion, or nonsense) and the number of parallel lines the mutation appear in. **A)** Histogram of the number of beneficial mutations of each type. **B)** Box plots of the beneficial mutations of each type with significant differences between types identified by a GLM denoted by stars; ns: 0.05 < p ≤ 1, ∗: 0.01 < p ≤ 0.05, ∗∗: 0.001 < p ≤ 0.01,∗∗∗: 0.0001 < p ≤ 0.001,∗∗∗∗: p ≤ 0.0001. **C)** Two-dimensional pointplot showing the mean and 95% confidence interval for the beneficial selection coefficients of each type, split by the number of lines the mutations are found in. **D)** Histogram of the number of beneficial mutations that are seen in exactly 1, 2, 3 or 4 evolutionary lines. **E)** Box plots of the beneficial mutations in exactly 1, 2, 3 or 4 lines with significant differences between groups denoted as in B). **F)** Two-dimensional pointplot showing the mean and 95% confidence interval for the beneficial selection coefficients in exactly 1, 2, 3 or 4 evolutionary lines, split by the mutation type.

For the beneficial tail, we also found that non-synonymous mutations have significantly higher selection coefficients than synonymous mutations (Figure 2A-C). Likelihood ratio tests from fitting a generalised pareto distibution showed that synonymous mutations have significantly lower (p-values < 0.0001) effect sizes in the beneficial tail with the fitness estimates were 22% lower (mean of 0.013 (0.0015) for synonymous mutations compared to 0.017 (0.019) for non-synonymous mutations in the MT2 (MT4) lines). However, we found that for the whole distribution, non-synonymous mutations are not more likely to be beneficial, or have higher selection coefficients, but do have a larger variance in fitness effects than synonymous mutations (Levene’s test, p-values = 0.0009). Therefore, non-synonymous mutations have larger beneficial and deleterious effect sizes than synonymous mutations. However, not all synonymous mutations are estimated to be neutral; some also have high beneficial fitness estimates, as has been observed in other populations (Shen et al. 2022).

We found that beneficial mutations that evolved independently in all four parallel lines are associated with higher fitness effects (Figure 2D-F) which agrees with theoretical predictions (Orr 2005). This was shown by both a GLM and non-parametric test (p-values < 0.001, 0.05, 0.01 for mutations present in all 4 lines to have higher fitness effects than mutations present in exactly 1,2 or 3 lines respectively). Likelihood ratio tests from fitting a generalised pareto distribution showed that the fitness effects of mutations present in all four lines were 34% higher compared to those present in only one line (mean of 0.023 (0.025) for mutations in all four lines compared to 0.017 (0.019) for mutations present in one line, measured in the MT2 (MT4) lines).

Parallel mutations are observed between all evolutionary lines and occur more than expected by random chance (SI8; parallel mutations). When comparing the selection coefficients of the same, parallel mutation inferred in the different lines in which it appeared, we find a weak but significant correlation. Furthermore, parallel mutations have significantly (p-value = 0.006) smaller differences between their selection coefficients in different lines than randomly chosen pairs of mutations (SI9; fitness estimates of parallel mutations).

### MPL estimates of mutational effects suggest a continual increase of population fitness that is consistent with experimental measures

We explored how the HIV-1 populations adapted over the evolution experiment. Mutations accumulate at an approximately constant rate while there is weak support for the fitness of fixed mutations to decrease over time (SI10; diminishing returns). This is consistent with previous observations made based on a simpler fitness measure (Movasati et al. 2026) using the initial mutation frequency increase.

To investigate the contributions of the estimated fitness effects to the population fitness, we combined them into genotype fitnesses. This was done by randomly placing the mutations onto genomes depending on their frequencies and then summing the individual fitness effects to give a genotype fitness (Methods; population fitness model). Note that this ignores effects of genetic linkage. We found that the genotype, or population, fitness continually increases over the long-term evolution experiment, though at a decreasing rate in the MT4 cell lines (Figure 3).

**Figure 3:**
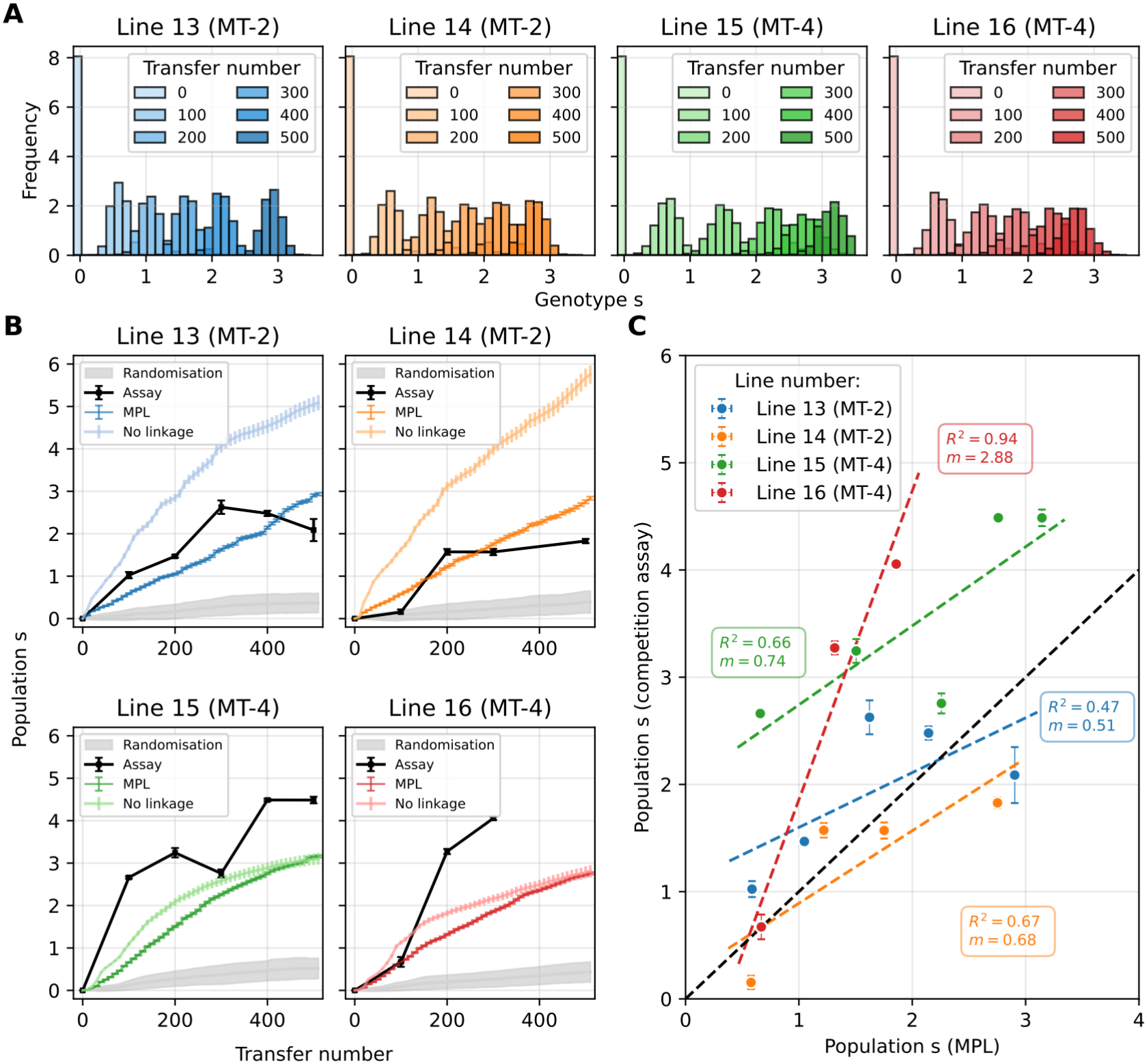
MPL estimates of mutational effects suggest a continual increase of population fitness that is consistent with experimental measures. **A)** Estimated genotype fitness distributions for each independent evolutionary line every 100 transfers. These distributions are estimated by choosing 1000 genotypes at random, simply according to the current frequency of each mutation, and then calculating their fitnesses, assuming additive fitness and ignoring linkage effects. **B)** Population fitness trajectories, and estimated standard deviations in the measurement, throughout the LTEE. Inferences using the MPL method are shown in darker colours, and inferences using the ‘no linkage’ method are shown in lighter colours, for every sequenced population (every 10 transfers). The fitness estimates from the ancestor competition assays done every 100 transfers are shown in black. Randomisation tests were done by shuffling the estimated selection coefficients from the MPL method across the observed mutations and recalculating the population fitness every 10 transfers. This preserves the overall DFE but randomises the selection coefficient for each mutation. The mean and standard deviation from 100 randomisation tests are shown as a grey solid line and grey shading respectively. The randomised population fitness increases slightly as the overall DFE for each line is slightly skewed positively but does not increase significantly compared to the MPL estimates. **C)** Population fitness estimated from the competition assays against the population fitness inferred from the MPL method, with a linear regression performed on each evolutionary line individually to show the correlation of the two fitness measures. When combined, the overall *R*^2^ value is 0.38 and the RMSE is 1.19.

We then compared these population fitness estimates to experimental measures. Dual infection/competition assays were performed to determine the relative fitness of the evolved populations compared to the ancestor population every 100 transfers in all four evolutionary lines (Methods; HIV-1 competition assays). T-cells were coinfected with a mixture of evolved and ancestor virus populations for seven days and the relative fitness was inferred using a regression method (Dunstan et al., *pre-print*, Sundar et al., *pre-print*). Comparing the population fitness estimates from the MPL method to those from the experimental competition assays, we found a good agreement (Figure 3B, C), with an overall *R*^2^ value of 0.38. The experimental population fitness estimates show a deceleration in all lines. However, the population fitness estimates derived from the MPL method in the MT2 lines do not show this, perhaps due to epistatic effects at later times that are not taken into account.

Performing sensitivity testing on the parameters required for the MPL method showed that the method is fairly sensitive the regularisation parameter, *γ*, and the window size for covariance estimation parameter, *δ*, but that they mostly change the magnitudes of all fitness estimates equally, and not their relative rankings or correlations to the competition assay estimates (SI11; sensitivity testing). We also used randomisation tests to show that the MPL method estimates the correct relative rankings of the fitness effects for the different mutations significantly better than random (Figure 3B).

We then compared the MPL method to a method named the ‘no linkage’ method, which assumes that all mutations are independent and are competing only with the wild-type allele (Methods; ‘no linkage’ method). This is equivalent to setting all non-diagonal terms of the covariance matrix to zero in the MPL method and hence ignoring any effects of genetic linkage. There is some correlation between the MPL fitness estimates and the ‘no linkage’ fitness estimates (SI12; ‘no linkage’ method). Comparing to the experimental population fitness estimates, the ‘no linkage’ method performs similarly to the MPL method in the MT4 cell lines but overestimates the population fitness in the MT2 cell lines (Figure 3B). The overall correlation disappears for the ‘no linkage’ method (*R*^2^ = 0.004) and the root mean square error (RMSE) increases from 1.19 for the MPL method to 1.93 for the ‘no linkage’ method.

### Simulations show that increased genetic drift can cause overestimation of fitness

To investigate the accuracy of the MPL and ‘no linkage’ methods under different conditions, we ran simulations of an evolution experiment, applied both methods, and compared the results to the true fitness values, both of individual mutations and of the population. Briefly, we simulated the evolution of a population of binary genomes, with the mutant allele fitness at each locus chosen at random from an asymmetric Gaussian distribution, for 1500 generations. The evolution assumed Wright-Fisher dynamics including selection and mutation (Methods; simulations).

We increased the magnitude of genetic drift in the simulated evolution experiment by reducing the population size. This caused the accuracy of both methods to decrease, but the MPL method remained more accurate than the ‘no linkage’ method (Figure 4). In particular, the ‘no linkage’ method often overestimated individual mutation fitness effects and therefore also the population fitness. A possible mechanism for this is that the increased genetic drift due to the lower population size can confuse the signal of selection, such as through nearly neutral mutations hitchhiking on beneficial backgrounds which can cause the overestimation of fitness. The MPL method is more robust to these effects as it uses the diffusion approximation to include a measure of the genetic drift, quantified through pairwise linkage information.

**Figure 4:**
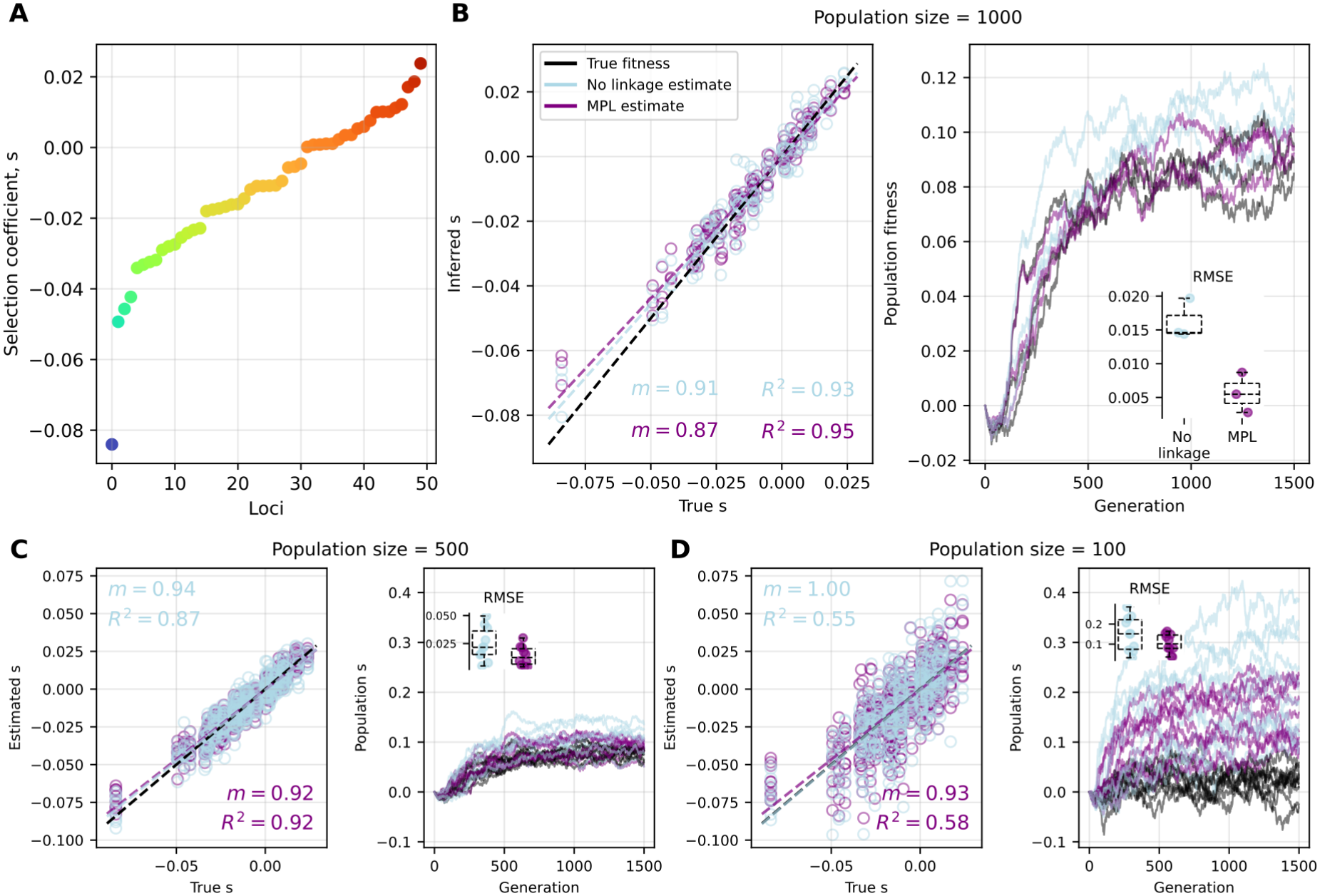
Simulations show that a lower population size can cause overestimation of fitness when not considering linkage. **A)** True selection coefficients of the mutant allele at each of the 50 loci used in the simulations. These are drawn from an asymmetric Gaussian distribution. Colors correspond to the selection coefficient. **B)** Results from 3 simulations, with a population size of 1000. Results from the MPL method are shown in purple, and results from the ‘no linkage’ method are shown in blue. True values are shown in black. Left: inferred selection coefficient against true selection coefficient for each of the 50 loci, with the gradient, *m* and *R*^2^ value from a linear regression on all simulations combined shown. Right: population fitness estimates over the evolution experiment for each simulation. Right inset: Box plots of the RMSE in population fitness over each simulation. **C), D)** Results as in B) but for 10 simulations, with population sizes of 500 and 100 respectively.

We also increased the genome length and found again that this can cause the ‘no linkage’ method in particular to overestimate the fitness (SI13; simulations increasing the number of loci). A reason for this may be that increasing the genome length increases the number of polymorphic loci, causing genetic diversity to build up quicker. The population then becomes more fragmented, leading to stronger genetic drift. Also a greater number of polymorphic loci can cause more prevalent hitchhiking, which is taken into account by the MPL method, but not the ‘no linkage’ method.

These two mechanisms (decreasing the population size and increasing the number of polymorphic loci) are two possible explanations for the overestimation of population fitness by the ‘no linkage’ method in the MT2 lines in the previous section (Figure 3). In the MT2 lines, there is a lower effective population size (Movasati et al. 2026), as well as a higher number of polymorphic loci (1049 and 1143 observed mutations in MT2 lines, compared to 973 and 927 in MT4 lines) and a higher number of fixed mutations (130 and 145 in MT2 lines, compared to 73 and 62 in MT4 lines). These in part lead to greater genetic drift in the MT2 lines, quantified by the magnitude of covariance terms (paired t-test has p-value < 0.00001, SI14; true covariance). A specific example of hitchhiking of neutral mutations was observed in line 13 (Movasati et al. 2026). This is a possible explanation for the overestimation of population fitness by the ‘no linkage’ method compared to the MPL method, particularly in the MT2 lines.

### No correlation of our fitness estimates with fitness estimates from two deep mutational scanning HIV-1 datasets

We investigated whether the fitness estimates found by applying the MPL method to the HIV-1 LTEE have any correlation to fitness estimates of HIV-1 found from deep mutational scanning (DMS) experiments (Haddox et al. 2018). Here, we used two HIV-1 datasets of protein mutations to the *env* gene of two transmitted founder viruses, BG505 and BF520. Fitness estimates have been found previously using an updated method to analyse the DMS results (Hong et al. 2024). We found no correlation between these estimated fitnesses, and the fitness estimates we derived here by applying the MPL method to the HIV-1 LTEE (Figure 5A). We also found no correlation if only mutations that achieve high frequencies in the LTEE were used, if we used individual DMS replicates or if the ‘no linkage’ method was used instead of the MPL method for the LTEE data. We showed through simulations that this is consistent with adding white noise with a standard deviation of 0.1 to both estimates (Figure 5B). The original DMS scanning estimates from (Haddox et al. 2018) also showed no correlation (SI15; original DMS).

**Figure 5:**
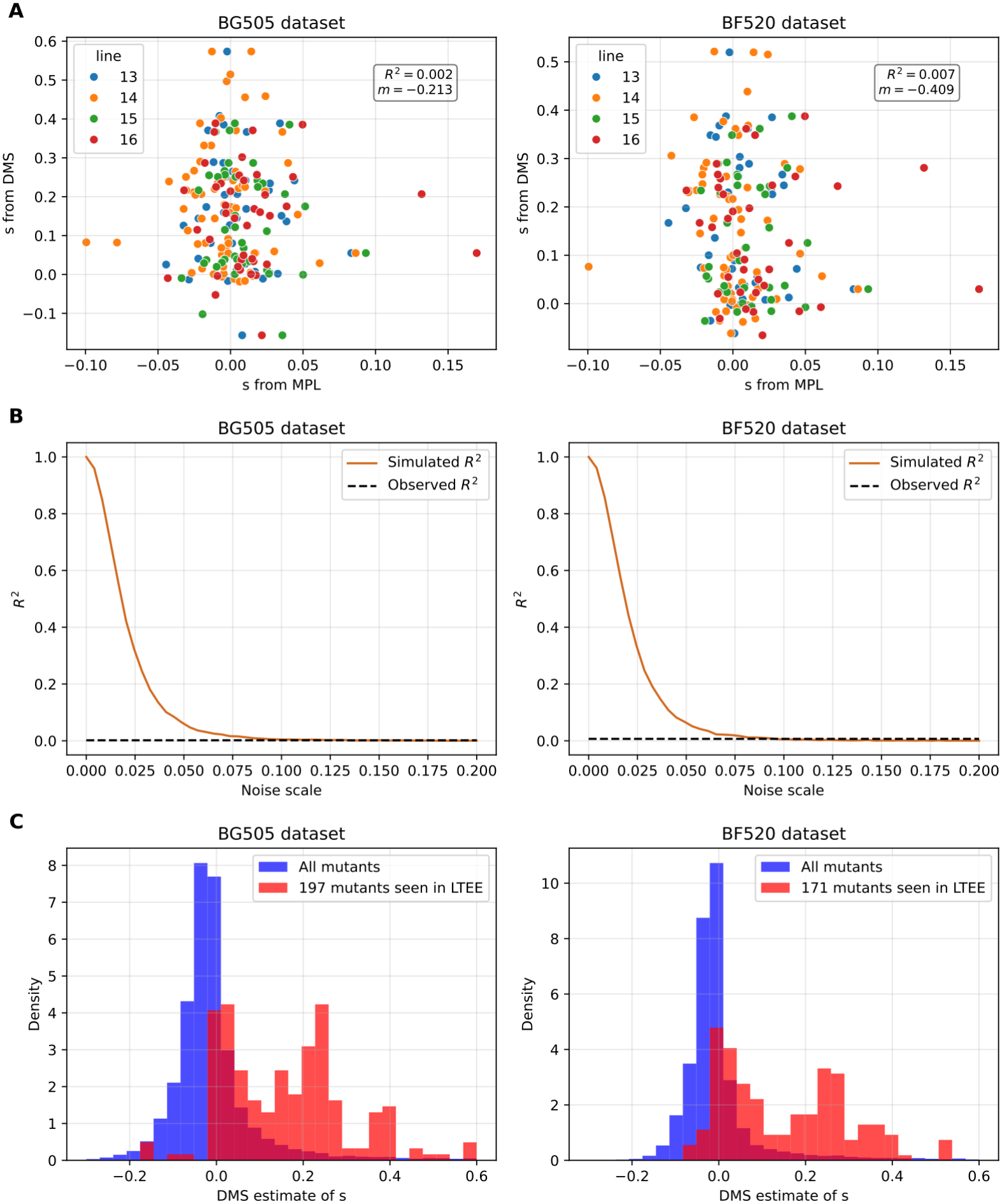
No correlation of fitness estimates with fitness estimates from two deep mutational scanning HIV-1 datasets. Results for the BG505 dataset are shown in the left column, and results for the BF520 dataset are shown in the right column. **A)** Scatter plot of estimated selection coefficients for mutations using the deep mutational scanning (DMS) method against that using the MPL method on the LTEE. Points are coloured according to which evolutionary line of the LTEE the mutation appeared in. The *R*^2^ value and gradient, *m* from a linear regression are shown. **B)** Two copies of the estimated fitness values derived using the MPL method for those mutations compared in A) are individually perturbed by adding white noise with a specific standard deviation (the ‘noise scale’), and then their correlation (*R*^2^ value) is calculated. This is repeated 100 times for 50 different noise scales between 0 and 0.2, and the mean *R*^2^ value over the 100 repeats is plotted against the noise scale (brown solid line). The true *R*^2^ value observed in A) is also plotted (black dashed line). **C)** Histograms of the fitness of all mutations in the DMS datasets (blue) and the subset also seen during the LTEE (red). Note that the y-axis is the density, not the absolute counts.

By comparing all protein mutation fitness estimates from the DMS datasets with the subset of those mutations that were also observed during the HIV-1 LTEE, we found that it is significantly more likely (p-value < 0.0001) for mutations observed during the LTEE to have a positive selection coefficient than mutations chosen at random from the DMS dataset (Figure 5C). This is expected as deleterious, or neutral mutations are less likely to emerge and subsequently rise in frequency than beneficial mutations during the HIV-1 LTEE.

## Discussion

We have investigated the adaptation of HIV-1 during a long-term evolution experiment by estimating the fitness effects of 4092 observed mutations using the high-throughput method, marginal path likelihood (MPL), which is able to take into account some effects of linkage disequilibrium and clonal interference (Sohail et al. 2021). This method enabled us to quantify the distribution of fitness effects (DFE), identify covariates of fitness effects, and compare fitness estimates to independent measures.

In particular, we could characterise the beneficial tail of the DFE in each evolutionary line. The beneficial tail is important for predicting the outcome of adaptation, including the probability of mutant fixation, the speed of adaptation (Desai and Fisher 2007; Good et al. 2012) and the extent of parallel evolution (Das and Krug 2022). From extreme value theory, the beneficial tail was originally assumed to be exponentially distributed (Orr 1998, 2003), but has more recently been extended to other distributions theoretically (Joyce et al. 2008; Rokyta et al. 2008) and experimentally in a range of systems including bacteria (MacLean and Buckling 2009; Couce et al. 2024), fungi (Fragata et al. 2018) and viruses (Foll et al. 2014). In particular, the beneficial tail is often observed to have a heavy-tailed distribution away from a fitness optimum and become exponentially distributed close to a fitness optimum. This implies that the HIV-1 populations in the LTEE were closer to a fitness optimum in the MT2 lines than in the MT4 lines.

We found that higher estimated fitness effects are associated with mutations in non-coding regions, and benefical mutations that evolved in parallel in all four evolutionary lines. These results agree with previous analysis on the LTEE that used simpler methods to estimate mutational fitneses such as the time to fixation (Movasati et al. 2026).

The MPL method accounts for linkage disequilibrium in its estimation of mutational fitness through pairwise mutation frequencies. This quantifies effects such as hitchhiking and clonal interference. We demonstrated the importance of including these effects by comparing fitness estimates to measures from experimental competition assays, and through simulations. Ignoring linkage effects can cause the overestimation of population fitness, particularly in cases of high genetic drift (mathematically, when *N* << 1/*s*, where *N* is the population size and *s* is the typical selection coefficient). This can occur when the effective population size is small, or if number of polymorphic loci is high.

Note that we only have a small part of the true pairwise genetic linkage information, since we used a short-read sequencing method. Therefore, we estimated the full pairwise linkage information from the frequency trajectories using a method that has been shown to perform well on simulated data (Li and Barton 2023). We found a fairly weak correlation between the partial true linkage information we can extract from the short-read data and the estimated linkage information for those pairs of mutations (SI14; true covariance).

The MPL fitness estimation method used still has several limitations. Firstly, it does not take into account higher order effects than pairwise linkage, including non-transitivity of fitness and epistatic effects, including global epistasis (Bank 2022; Diaz-Colunga et al. 2022). This could explain why fitness measurements from the competition assays show a deceleration in population fitness over the long-term experiment, but those derived from the MPL method do not. An extension to the method can consider epistatic effects (Sohail et al. 2022) but this is not used here. The population fitness model used also ignores epistatic effects as it assumes additive fitness. Secondly, the MPL method assumes effects of recombination are very small, which may not be the case during the LTEE (Bertels et al. 2019). Thirdly, the fitness estimates are assumed to be time independent and so can be thought of as an average fitness over the experiment. A recent extension to the method allows the fitness estimates to vary over time (Gao et al. 2025) but this is not used here. Overall, the MPL method gives a ‘first-order’ estimate of the fitness effects of observed mutations, given the context within which they existed.

We find no correlations between the estimated mutational fitness effects of HIV-1 from the MPL method, and estimates from deep mutational scanning (DMS). DMS estimates the fitness effects of all possible mutations to a gene by generating large mutant libraries, subjecting them to bulk functional selection for a short time, and using deep sequencing to measure their frequencies pre and post-selection (Fowler et al. 2010; Fowler and Fields 2014). Note that we could only compare non-synonymous substitution mutations in the *env* gene which appeared during the LTEE and had to first convert these DNA mutations to protein mutations. The lack of correlation is consistent with adding Gaussian noise with a standard deviation of 0.1 to both estimates. Possible sources of noise include effects of the genetic background the mutation appears on, including epistatic effects, and the experimental environment the mutation experiences during the LTEE. The consensus sequences for the *env* gene used in both methods was not identical (91% of compared mutations had the same original amino acid). In the DMS method, stochasticity can result from the short time period used for selection, and the low frequency some mutations appear in.

Overall, we have demonstrated the ability of the MPL method to predict population fitness in a HIV-1 LTEE from high throughput longitudinal sequencing data and have highlighted the importance of including effects of genetic linkage. This will be crucial when advancing methods to more accurately predict viral adaptation in a range of theoretical, clinical and epidemiological applications.

## Methods

### HIV-1 Long-Term Evolution Experiment (LTEE)

Detailed descriptions of the passaging of HIV-1, the sequencing of the HIV-1 genome, and the initial data processing of the raw sequencing data can be found in previous publications (Bertels et al. 2019; Bons et al. 2020; Movasati et al. 2026). In summary, four independent evolutionary lines of HIV-1 were passaged on two different human leukaemia T-cell lines; two on MT-2 cells, and two on MT-4 cells. The lines were transferred twice a week, once after 3 days and once after 4. The HIV-1 virus replicates in about 24 hours, so each transfer most likely included 3 or 4 generations. 510 transfers were done in total (this corresponds to 1785 generations or almost 5 years).

The same ancestor strain, HIV-1 NL4-3, was used to initialise all four lines. The HIV-1 full-length plasmid pNL4-3 and the two T-cell lines were obtained through the AIDS Research and Reference Reagent Program, Division of AIDS, NIAID, NIH from Dr. Malcolm Martin and Dr. Douglas Richman, respectively.

The ancestor population, and the evolved populations of each evolutionary line every 10 transfers, were sequenced using the Illumnia MiSeq next-generation sequencing platform, which provides paired-end data, of length 250 base pairs.

The raw sequencing data was aligned to the reference (NL4-3, Genbank accession number AF324493.2) using BWA-MEM and a mapping quality threshold of 35 was used to discard low-quality reads. Mutations to the ancestor (consensus sequence of the ancestor population) were then identified. Only positions where the sequencing coverage (total number of sequences at a position in a sample) was greater than 1000 were kept, which covers almost all of the genome. The number of reads with each mutation was recorded, as well as the number as a fraction out of the total coverage in that sample. All mutations with a fraction at least 0.001 are stored.

### Data pre-processing

Firstly, the frequency trajectories of some mutations suddenly dropped to zero from a high frequency and then returned to a similar high frequency one or two samples later. These are not the true dynamics and instead are sequencing artifacts that arise due to patchy coverage, particularly at the ends of the genome. Therefore, we smoothed over these artifacts by replacing the zero values with the average of the two values either side of the ‘drop’.

The trajectories of deletion mutations were particularly noisy since they are difficult to detect in the sequencing data. Often the trajectories jumped between very low and very high frequencies, which would cause unreliable inference from the MPL method. Therefore, we only kept deletions which have an intermediate frequency (between 0.05 and 0.95) for at least 5 samples. We then examined the remaining trajectories and found that there are often several deletions in the same genome region with very similar trajectories, most likely due to sequencing errors. We therefore combined these trajectories into one deletion covering the whole region.

We also introduced a length and a frequency threshold for the mutation trajectories. We only kept mutations that have a trajectory with at a length at least 10 (defined as the number of samples with a non-zero frequency) and with a maximum frequency at least 0.05. The MPL inference was shown to be robust to these length and frequency thresholds (Supplementary information; sequencing depth). Note that we removed non-polymorphic sites. By examining the MPL method, we see that the selection coefficients of zero mutant trajectories will be estimated (before normalisation) to be;

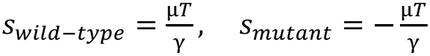

where *T* is the total time of the experiment. This quantifies the difference between the observed frequency and the expected frequency due to mutations to the mutant allele, normalised by the coefficient γ. For the wild-type, the mutations would be expected to reduce the frequency, and so since the frequency actually remains at 1, the selection coefficient is inferred to be positive. For the mutant, since the frequencies are lower than expected (mutations producing the mutant from the wild-type would be expected to increase its frequency), the selection coefficients are inferred to be negative. This analysis has been done for the binary genome case, but the results for multiple alleles are analogous. Also, the inference of selection coefficients at other sites is not affected by the zero mutant trajectories, and so we can remove these non-polymorphic sites from the calculation with no effect. We therefore effectively considered a smaller genome by only keeping (significantly) polymorphic sites.

### MPL method

The MPL method for inferring selection coefficients of mutations from genetic time series data is accurate and computationally efficient for high-throughput data (Sohail et al. 2021). The method assumes Wright-Fisher dynamics including selection (assumes additive fitness for calculating genotype fitness from individual mutation fitnesses), mutation and recombination. The stochastic system is approximated using a diffusion approximation and can then be used to find the probability of a ‘path’ (the frequency trajectory of a mutation over time) given some selection coefficients. This requires the allele frequencies, *x_i_*, at each time point *t*_0_ < *t*_1_ < ⋯ < *t_K_*, as well as the proportion of individuals in the population at a given time that have mutant alleles at both loci *i* and *j*, *x_i_*_j_, at each time point *t*_0_ < *t*_1_ < ⋯ < *t_K_*.

The most likely selection coefficients are then found by maximising the path probability using Bayesian inference with a Gaussian prior (mean zero and standard deviation 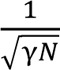 where γ is a regularisation parameter and *N* is the population size). This gives an analytical solution for the maximum likelihood selection coefficients. For a binary genome (only one possible mutant allele at each locus), and a symmetric mutation probability per locus per generation, µ, the solution is:

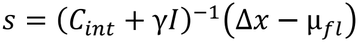

where:

- *C_int_ = Σ^K−1^_k=0_Δt_k_ C(x(t_k_))* is the integrated covariance matrix
- *C_ij_(x(t))* = {*^x_i_(t)(1 − x_i_(t))^ i = j* _*x_ij_(t) − x_i_(t)x_j_(t)*_ *i ≠ j* is the covariance matrix
- *γ* is a regularisation parameter
- *I* is the identity matrix
- Δ*x* = *x*(*t_K_*) − *x*(*t*_0_) is the overall change in mutant allele frequency
- *μ_fl_* = μΣ*^K−1^* _k=0_Δt_k_ (1−2x(t_k_)) is the integrated mutational flux vector where 1 is the vector of ones

In practise, to improve the accuracy of the integrated covariance matrix and the integrated mutational flux vector, the trajectories are assumed to be piecewise linear between measurements. The method can be extended to include multiple alleles at each locus as well as different mutation probabilities between all alleles at each locus.

The parameters used when applying the MPL method to the HIV-1 LTEE data were a constant Δ*t_k_* = 35 generations, γ = 5, and mutation rates from Zanini et al. 2016. This provides the mutation rate per site per day from each nucleobase to any other nucleobase. We assumed these rates to be equal to the rate per site per generation in our experiment, since the generation time *in vitro* is around 24 hours. A drawback is that the rates in Zanini et al. 2016 were calculated *in vivo* whereas our experiment was performed *in vitro*.

For each mutation, the wild-type trajectory was also included, with the frequency calculated by subtracting the mutant frequency trajectory from 1. When there were multiple substitutions present at the same locus, the wild-type frequency was calculated by subtracting the sum of all allele frequency trajectories from 1. All selection coefficients inferred for each locus were then normalised by subtracting the wild-type selection coefficient at that locus. This ensures that the wild-type has a selection coefficient of 0 and improves the overall accuracy of the inference.

### Including insertions and deletions in MPL

Insertions and deletion mutations were treated as single individual mutations, with the same weight as each substitution mutation. This means the inferred fitness of the insertion or deletion is then not dependent on its length. They were given new ‘proxy’ positions with values greater than all substitution mutations. A ‘-‘ allele was included in the MPL method, with the mutation rate to and from all other alleles set to 10^−9^. Insertions were characterised by a transition from ‘-‘ to allele ‘A’ and deletions by a transitions from ‘A’ to ‘-‘. Here, allele ‘A’ is a stand-in for the true inserted or deleted sequence and doesn’t impact the inferred selection coefficient as the mutation rates involving ‘-‘ are assumed to be equal and very small. The wild-type trajectory was calculated for each insertion and deletion individually and used to normalise the inferred selection coefficient as above. Covariance with all other mutations including substitutions was estimated as with substitution mutations.

Note that there will be some substitution and insertion mutations that appear on parts of the genome that are then subsequently deleted, and also that the substitution or insertion mutation can exist at the same time as a deletion mutation over the same region within a population, but on separate genomes. In the method, the substitution/insertion and the deletion are assumed to be separately varying frequency trajectories that might even sum to more than 1. The substitution/insertion frequency is thought of as the proportion of genomes with that mutation out of all genomes without the deletion. This ignores any effects from deletions that are not picked up in the sequencing data (for example some deletions are only visible in the coverage data) or effects from other sequencing issues. A few trajectories can be seen to drop instantly from a high frequency to zero because of this effect; they disappear when the coverage falls below the threshold of 1000 reads as the deletion rises to fixation. This can cause the inferred mutation selection coefficient to be deleterious not necessarily correctly.

### Estimating the covariance matrix

Since the sequencing data from the HIV-1 LTEE is short-read data, we could not calculate the full true covariance matrix for the MPL method. We instead used a method from Li and Barton 2023 to estimate the covariance matrix from single allele frequency trajectories. This is possible as these trajectories do contain linkage information; alleles which are on the same genetic background will have frequencies that vary in the same way.

The method involves first calculating the estimated covariance matrix, *E_ij_*(*x*(*t*)), defined by:

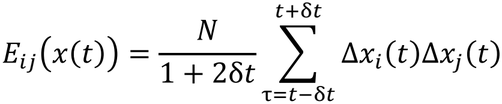

where Δ*x_i_*(*t*) = *x_i_*(*t* + 1) − *x_i_*(*t*), *N* is the total population size, and the time window [t−δ*t*, *t* + δ*t*] contains 1 + 2δ*t* generations. We take δ = 3 (and *t* = 35 generations per 10 transfers) for the HIV-1 long-term evolution experiment data.

Since the variance (diagonal) terms can instead be calculated directly from the allele frequencies, they can used to calibrate and normalise the estimates. The estimates of the covariance (non-diagonal) terms are rescaled by the scaling matrix, 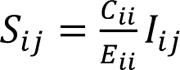, so that;

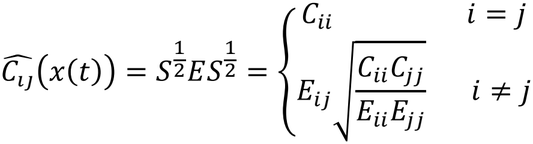

Doing this normalisation also means that we don’t need to know the population size, *N*, which can be hard to estimate.

To integrate this matrix accurately over time, for the MPL method, the allele frequency trajectories and pairwise allele frequency trajectories are assumed to be piece-wise linear in time between measurements. First, the pairwise allele frequency trajectories must be found from the normalised, estimated covariance matrix, 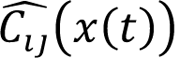, by:

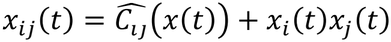

The integrated covariance matrix can then be found from these trajectories in the same way as with MPL.

### Classification of the distribution of the beneficial tail

Extreme Value Theory predicts that the beneficial tail (*s* > 0) of a distribution of fitness effects (DFE) will be described by the Generalised Pareto Model (GPM), with parameter κ (Rokyta et al. 2008), which is defined by the probability density function;

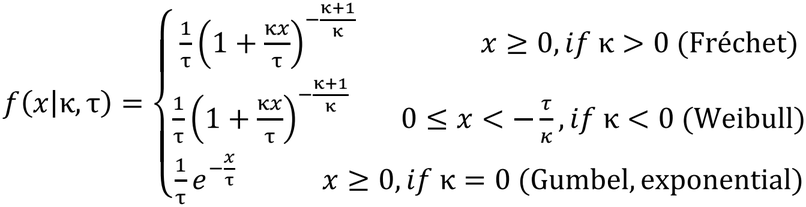

Here, τ is the scale parameter.

To determine which distribution best describes the beneficial tail of the estimated DFE in each evolutionary line, we first used a maximum likelihood estimate to fit each distribution to the beneficial DFE. We then used this maximum likelihood for each distribution in a likelihood ratio test to compare the null hypothesis of the exponential distribution (shape parameter, *κ* = 0) to the other two distributions with κ ≠ 0;

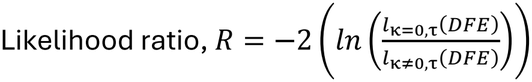

where *l***_κ_**(*DFE*) is the likelihood of the DFE data points, given the GPM distribution with parameter κ equal to zero, or the most likely non-zero estimate. This ratio was compared to a chi-squared distribution with one degree of freedom, as there is one extra parameter for the κ ≠ 0 distribution, to determine whether the null hypothesis of κ = 0 should be rejected or not. A significance level of 0.05 was used.

### Statistical tests on mutational fitness effects

We performed various statistical tests to explore how several characteristics of the mutations observed during the LTEE are associated with their inferred fitness effects. The characteristics included were the cell type (MT2 or MT4), line number (13, 14, 15 or 16), mutation type (non-coding substitution, synonymous, non-synonymous, insertion, deletion, or nonsense) and the number of parallel lines the mutation appears in.

For the beneficial tail of the distribution (*s* > 0), we used a custom likelihood function to fit the generalised pareto distribution (GPD), as explained above, to the data. This allowed the shape parameter, κ, to vary between cell types, and the scale parameter, τ, to vary between the evolutionary line, mutation type, and parallelism of the mutation (whether it appears in 2, 3 or 4 evolutionary lines). This was done by defining the parameters κ and τ in the GPD by;

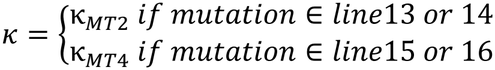

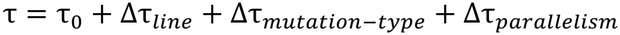

where

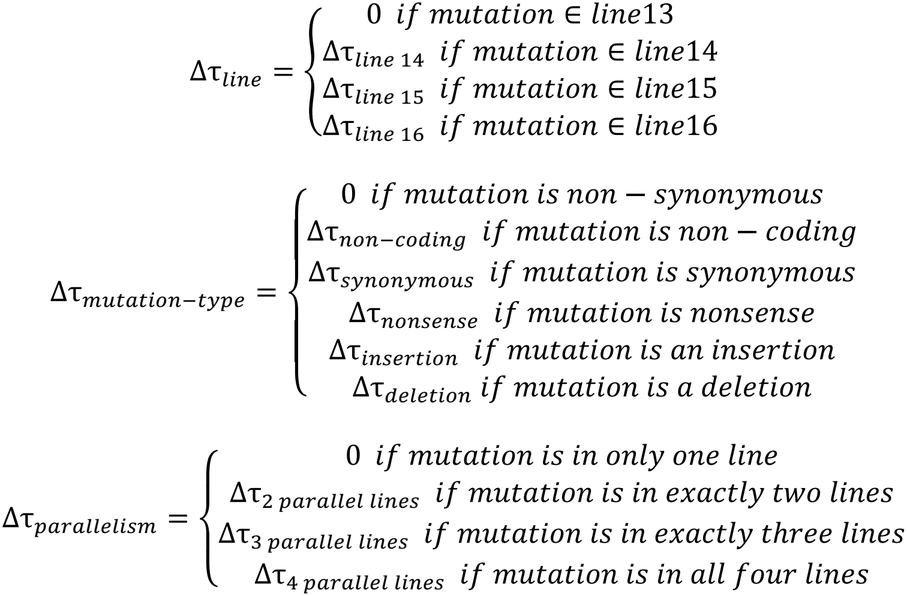

Therefore, the scale parameter, or equivalently the mean of the distribution, takes a ‘basic’ value, τ_0_, for non-synonymous mutations that only evolved in line 13 and then is allowed to vary by an amount Δτ for different mutation charateristics. This likelihood was then maximised over all data to find an estimate of all parameters. We then performed likelihood ratio tests between this likelihood and a likelihood with the appropriate Δτ = 0 to show whether this characteristic has a significant association with the estimated fitness effects. This also gave us an estimate of the effect size, Δτ which we converted to an effect size of the mean of the distribution using 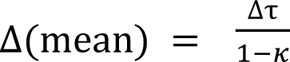.

To explore a different family of distributions, we also fitted a general linear model (GLM) to the data to explore whether any of the characteristics have significant associations with the fitness effects. We used the gamma family for the beneficial tail of the distribution, and found that this reasonably fits the data. All characteristics were taken to be linear and no interaction terms were considered. Significant characteristics were investigated using a post-hoc Tukey’s range test to find significant pairwise differences. In the same way, an ANOVA test was performed on all mutations in the distribution, not just beneficial mutations. This assumes normality of the residual distributions.

We also performed non-parametric tests on both the beneficial tail of the distirbution, and the full distribution of fitness effects, namely Kruskal-Wallis rank tests. These show whether fitness effects are significantly different between mutations with different characteristics, without relying on an assumpton of the distribution. Post-hoc pairwise comparisons were done using Dunn’s test.

Finally, we performed a contingency test to determine whether the fraction of mutations that were estimated to be beneficial is significantly higher than expected for any characteristics of the mutation. This was done by comparing the observed proprotion of beneficial mutations to expected proportions, and examining the standardised residuals in cases with a significant difference.

### HIV-1 dual infection/competition assays

To determine the relative fitness of the evolved populations, dual infection/competition assays were performed against the ancestor strain (Sundar et al. pre-print). This was done for evolved populations from all four evolutionary lines, every 100 transfers. This involved the coinfection of cells with an equal mixture of the evolved virus population and the ancestral virus. Cell-free supernatant containing the replicating virus was collected on days 0, 2, 3, 4 and 7 post infection. An RT-qPCR was performed on each sample to generate specific cDNA before quantifying the total viral titre of HIV-1. Then an AS-qPCR was performed to determine the fraction of evolved to ancestor virus. This was possible due to a specific mutation (T9528G) that fixed in all four lines before 100 transfers.

Relative fitnesses of the evolved populations were determined from fitting a linear regression of the logarithmic abundance ratio 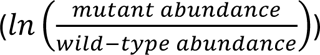 against time. For assays with sufficient time points, a quadratic regression was used instead which allows for effects of a heterogenous mutant population (Dunstan et al. *pre-print*). The standard deviation in the population fitness was also estimated.

One detail is that the population fitness estimates from the competition assays assume that one generation of HIV-1 lasts 1.2 days rather than simply 1 day and so we multiplied those estimates by 1.2 before comparing them to the estimates from MPL.

### Population fitness model

The MPL inference method gives an estimate for the fitness of each individual mutation. In order to compare these fitness estimates to the relative population fitness measured by the ancestor dual infection/competition assays, we need a method to estimate the population fitness from the individual mutation fitnesses. For a population with *M* different mutations, with frequencies *x_i_*, and inferred selection coefficients *s_i_*, for *i* = 1,…, *M*, we define;

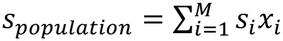

This is the average selection coefficient for genomes in the population, assuming additive fitness, or that mutations are randomly arranged across the genomes (no linkage disequilibrium). This was done to calculate the estimated population fitness of every sequenced population where we have the allele frequency information (every 10 transfers).

### ‘No linkage’ method

This method has been adapted from Marée et al. 2000, which presents a method for calculating the population fitness of a mutant strain, when competing with a wild-type strain.

Taking *t* to be the time in units of generations, we have the following exponential growth models for a wild-type and mutant variant with selection coefficient *s*. *W* is the number of wild-type individuals and *M* is the number of mutant individuals.

- *dW/dt = (1 − δ)W + μ(M − W)*
- *dM/dt = (1 + s − δ)M + μ(W − M)*

Here, δ is the death rate per generation for both wild-type and mutant individuals, and µ is the mutation probability per generation, both from the wild-type to the mutant and vice-versa. This symmetric mutation assumption can be relaxed later.

We then calculate how the frequency of mutant individuals changes over time, as this is what we measure in the real-world. This is defined by 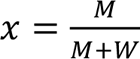. We find the logistic growth differential equation:

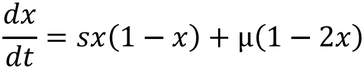

To find the selection coefficient estimate, we first integrate from 0 to *T*; the end of the measured time period, and rearrange to find *s*.

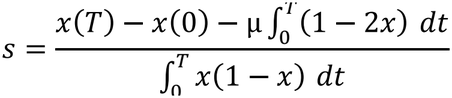

From real-world data, we don’t know the entire mutant frequency trajectory, and instead have discrete measurements at certain time points, say *x*(*t*_0_) < *x*(*t*_1_) < ⋯ < *x*(*t_K_*). Therefore, we approximate the integrals with sums to give the selection coefficient estimator:

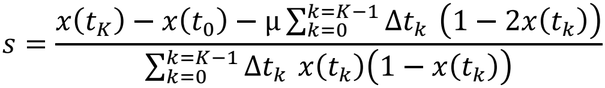

Note that this estimator is the result of the MPL method, if the non-diagonal terms of the covariance matrix, *C*, are zero (i.e. no linkage disequilibrium), and the regularisation parameter, γ = 0. Hence, this is an equivalent method to the MPL method, if we ignore linkage disequilibrium.

### Simulations

A population of 1000 individuals was simulated to evolve for 1500 generations under Wright-Fisher dynamics including selection and mutation. Sequencing was also represented by randomly sampling the population at appropriate time steps. Each genome was a binary genome of 50 loci, with each locus having a wild-type allele (selection coefficient, *s* = 0) and a mutant allele. The selection coefficients for the 50 possible mutant alleles were chosen at random from an asymmetric Gaussian distribution (with a heavier positive tail than negative) and were the same for all individuals. The fitness of each genotype was then found additively from the selection coefficients of each mutant allele appearing on the genotype. The mutation rate was assumed to be constant at 10^−3^ per locus per generation and was symmetric from the wild-type allele to the mutant allele and vice versa. The initial population was taken to consist of three random genotypes with approximately equal frequencies. The population fitness was calculated as the average genotype fitness of the population.

For each simulation, the MPL and ‘no linkage’ methods were used to infer the selection coefficients of each individual mutation on the genome, and then the overall population fitness at each time step by taking a weighted sum of the individual mutations present in the sequenced population at that time step. The true and estimated selection coefficients could then be compared, as well as the true and estimates population fitness values at each time step. The root mean square error (RMSE) for the population fitness estimates across the simulation was calculated by;

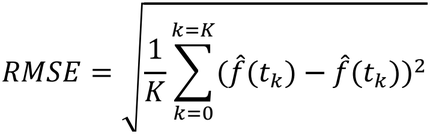

where the population was sequenced at time points *t*_0_ < *t*_1_ < ⋯ < *t_K_*, and *f̂*(*t*), *f*(*t*) are the estimated and true population fitnesses respectively.

## Data and Code

An updated repository containing all of the code and data (except sequencing data) can be found on GitHub at https://github.com/jenny-dunstan/HIV_LTEE_fitness_estimation. The specific code and data (including aligned sequencing data) used for this version can be found on Zenodo at https://doi.org/10.5281/zenodo.24590954. Raw sequencing data published alongside Movasati et al. 2026 can be found in the NCBI’s Sequence Read Archive (SRA) under the accession number PRJNA506879.

## Acknowledgements

We would like to thank John Barton and Sebastian Bonhoeffer for their useful insights. This work was supported by core funding from ETH Zürich and by an unrestricted research grant by Gilead Sciences [Grant No. 13849 to K.J.M.].

