## Supplementary Information for "Estimating fitness effects of mutations that evolve in a long-term evolution experiment of HIV-1"

### Authors


Jenny Dunstan[1], Sneha Sundar[1], Ali Movasati[1,2], Rongfeng Chen[2], Christoph Liechti[2], Kathrin Neumann[2,3], Christine Leemann[2], Karin J. Metzner[2], and Roland R Regoes[1]

[1]Institute of Integrative Biology, ETH Zurich, Zurich, Switzerland
[2]Division of Infectious Diseases and Hospital Epidemiology, University Hospital Zurich, Zurich, Switzerland, Institute of Medical Virology, University of Zurich, Zurich, Switzerland
[3]Institute for Regenerative Medicine, University of Zurich, Zurich, Switzerland

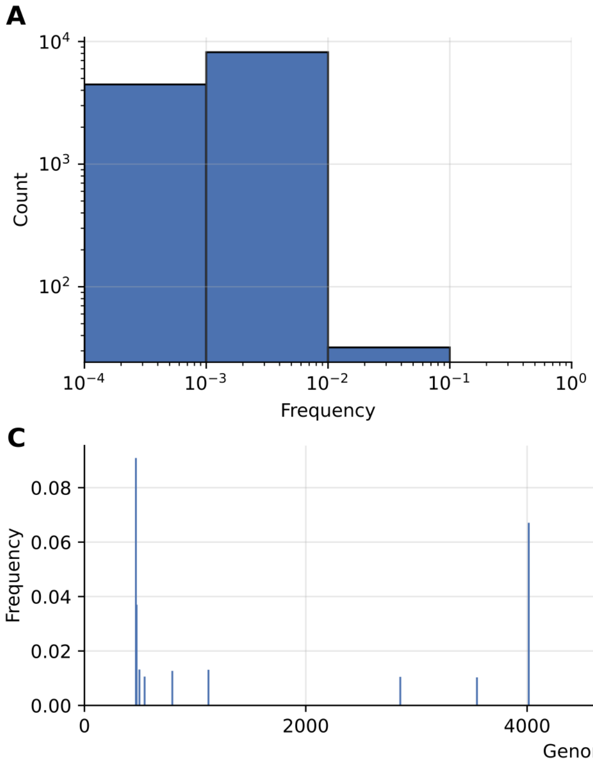


**SI1: The ancestor population is almost homogenous. A)** Histogram showing the number of mutations in the ancestor population with different frequencies, to a lower limit of 0.0001 which is the quality threshold. Both axes use a log scale since there is a large variation in the frequencies of the mutations, as well as the number of mutations with different frequencies. **B)** The same plot as in A), but now only with mutations that have a frequency above 0.01. Axes are no longer on log scales. There are only 31 such mutations, 30 of which are substitutions and 1 of which is an insertion. There are no mutations with a frequency above 0.1. **C)** The 31 mutations with a frequency above 0.01 are plotted as vertical bars with the x-position representing the genome nucleotide position, and the height of the bar representing the frequency. Many of the mutations are clustered near the end of the genome.

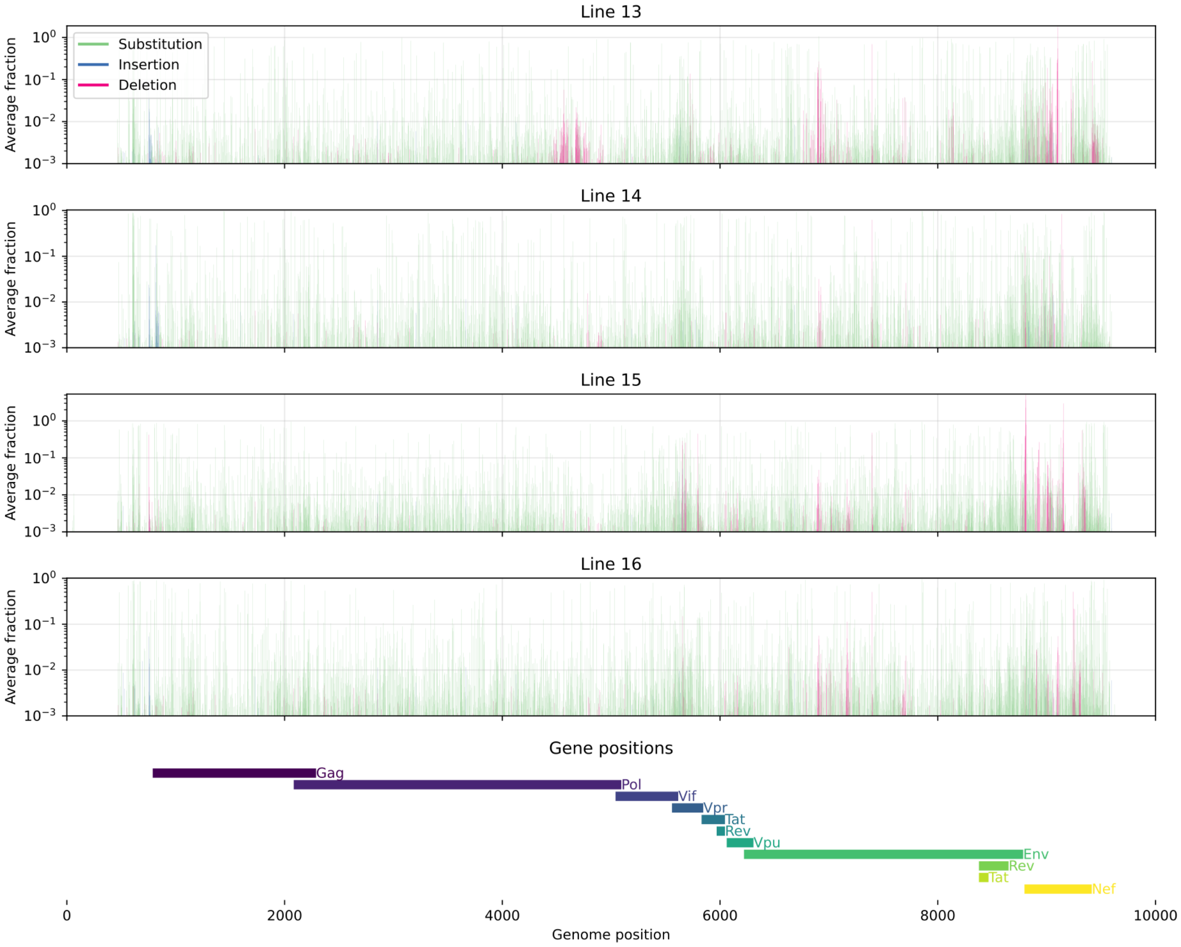


**SI2: Mutations are observed across the HIV-1 genome.** All polymorphic loci observed in each evolutionary line during the long-term evolution experiment are plotted as vertical bars with the x-position representing the genome nucleotide position and the height of the bar representing the average mutant fraction at that loci (summed over all mutant alleles at that position). The y-scale used is a log scale. The colour of each bar represents the most frequent mutation type at that genome position; substitution (green), insertion (blue) or deletion (pink). The gene positions of the HIV-1 genome are also shown for reference. There are 1049, 1143, 973, and 927 mutations in line 13, 14, 15 and 16 respectively, of which most are substitution mutations (4002 substitutions, 38 insertions, 52 deletions total). Mutations are observed in all 9 HIV-1 genes as well as in non-coding regions in all evolutionary lines.

| **Column heading** | **Description** |
| --- | --- |
| pos | The genome position of the mutation, numbering from 0, 1, .... |
| new | For substitutions; the new nucleotide after the mutation. For insertions; ‘i:’ followed by the inserted sequence. For deletions; ‘d:’ followed by the number of nucleotides deleted. |
| line | The evolutionary line the mutation was found in (parallel mutations will have multiple rows with the same ‘pos’ and ‘new’). |
| type | 'substitution’, ‘insertion’ or ’deletion’ |
| gene | The gene that this mutation lies in, or ‘-’ if the mutation is in a non-coding region. |
| muttype | For substitutions; whether it is ‘Synonymous’, ‘Non-synonymous’ or in a ‘Non-coding’ region. For insertions and deletions; ‘Insertion’ or ‘Deletion’ respectively. |
| details | The amino acid change if it is a non-synonymous substitution given by gene position:old->new. The amino acid if it is a synonymous substitution given by gene position:amino acid. ‘-’ for non-coding, insertions and deletions. Gene positions are numbered by: ‘start codon’, 1, 2, .... |
| Max frequency | The maximum frequency of the mutation over all 51 samples. |
| Length | The number of samples out of all 51 in which the mutation is present. |
| Mean pop size | The average coverage (number of reads) across all samples with that mutation. |
| s | The estimated selection coefficient from the MPL method. |
| std | The estimated standard deviation in the selection coefficient from the MPL method. |
| s no linkage | The estimated selection coefficient from the ‘no linkage’ method. |
| std no linkage | The estimated standard deviation in the selection coefficient from the ‘no linkage’ method. |

**SI3: Mutation table columns.** Table explaining the meaning of each column heading in the mutation table (Data and code; mutation table).

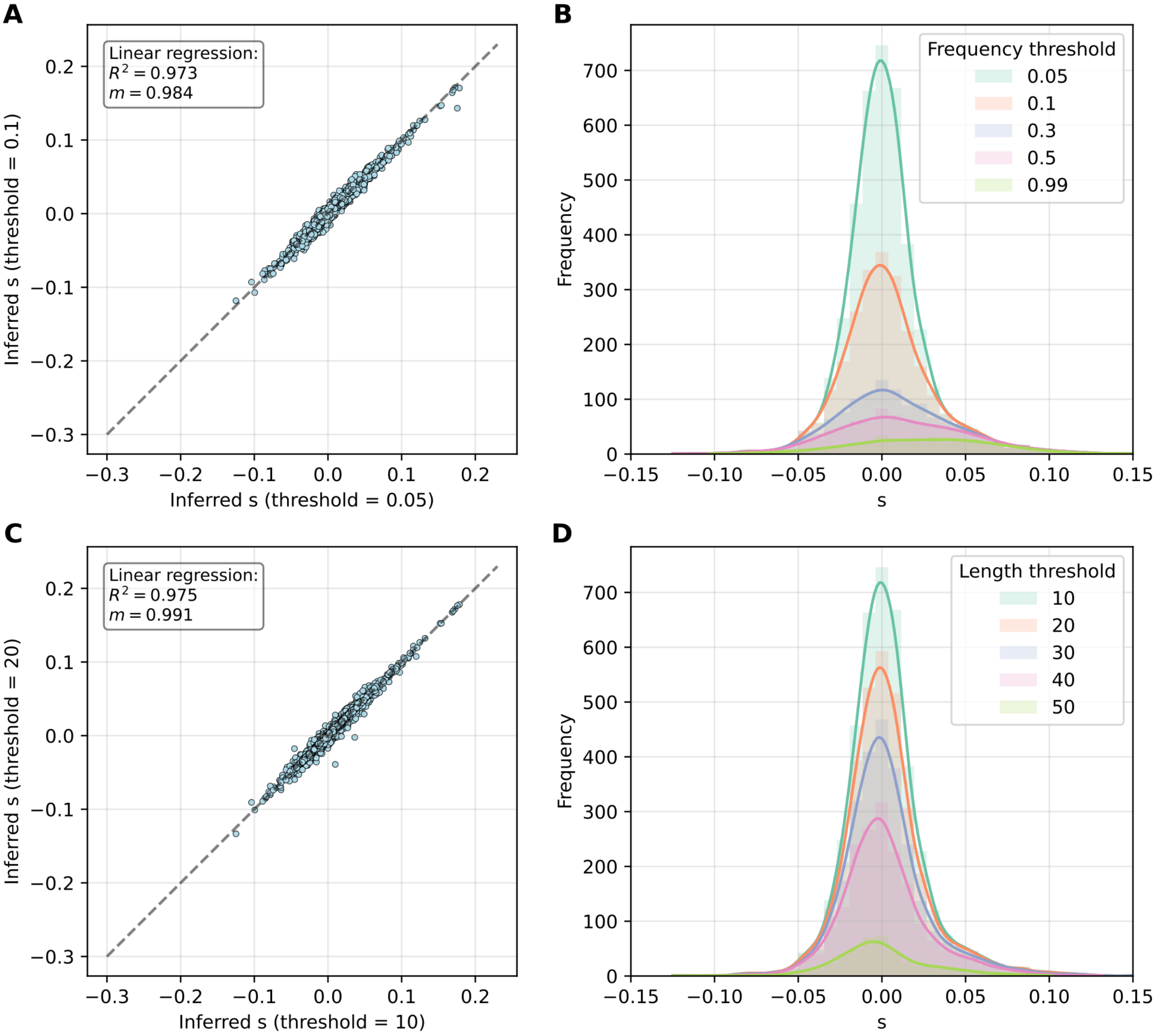


**SI4: Fitness estimation method is robust to sequencing depth.** The analysis to estimate selection coefficients of mutations observed during the long-term evolution experiment was repeated with a higher length threshold of 10 transfers **(A,B)** instead of 5 transfers, or a higher frequency threshold of 10% **(C,D)** instead of 5%. The inferred selection coefficients for the same mutations under both thresholds are compared using scatter plots **(A,C)**. A strong correlation is seen in both cases ($R^2 = 0.973$ for the frequency threshold and $R^2 = 0.975$ for the length threshold) showing that the inference method is robust to changing the sampling depth. The overall inferred DFE is then compared for many different thresholds **(B,D)**. Since the inferred selection coefficients correlate very well when repeating the analysis with two different thresholds seen in (A,C), we simply subsample the inferred selection coefficients when using the lowest threshold, to obtain the DFE with higher thresholds. The DFEs are shown for a range of length thresholds **(B)** and frequency thresholds **(D)**. Lowering the thresholds mainly adds more mutations that are inferred to be approximately neutral, which is to be expected as there is little information about these mutations in the data (they have short or low trajectories).

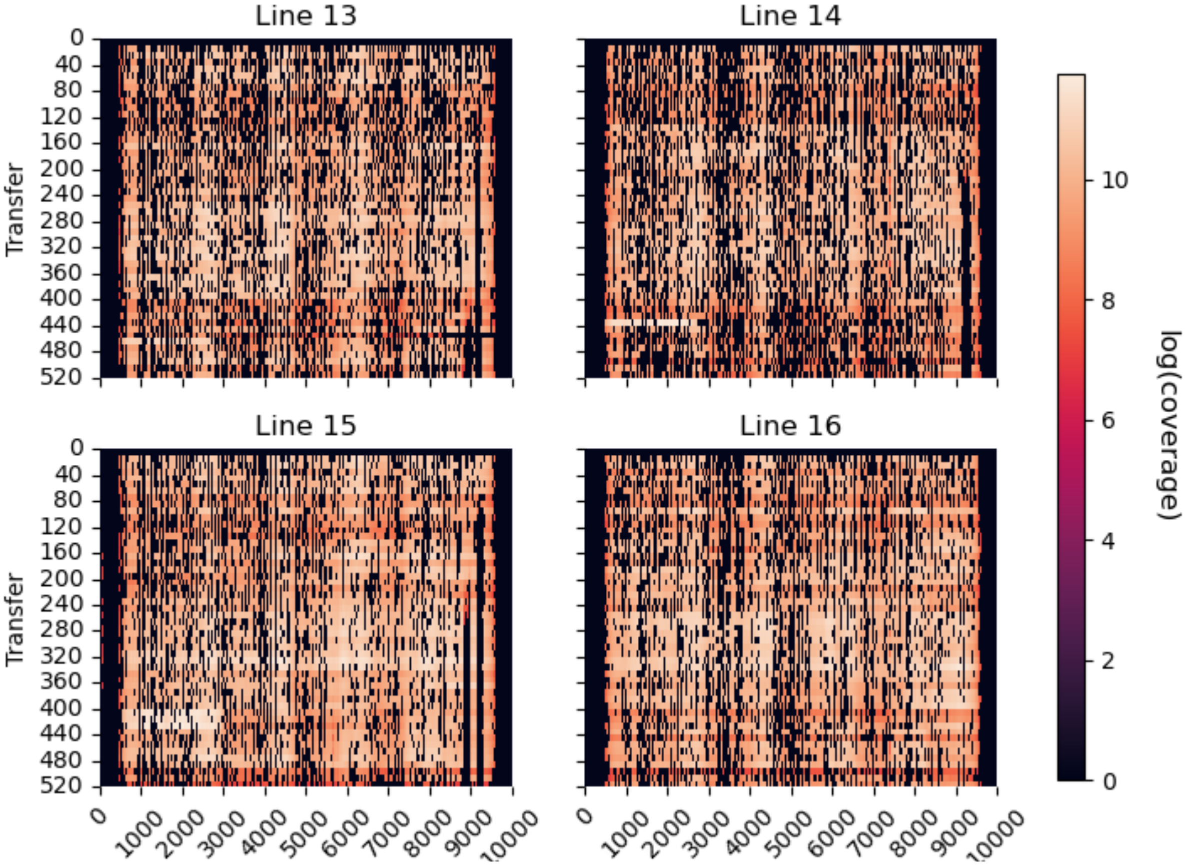


**SI5: Coverage heatmaps.** Heatmaps of sequencing coverage at each genome position and each sample, for each evolutionary line. Cells are coloured according to the log(number of reads) at that position in that sample, with lighter colours corresponding to higher numbers of reads, and black corresponding to no reads. There are some continuous regions of zero coverage which most likely correspond to deletions, particularly in the *nef* gene near the end of the genome in lines 13, 14 and 15. A high resolution version of this figure can be found on https://doi.org/10.5281/zenodo.24590954.

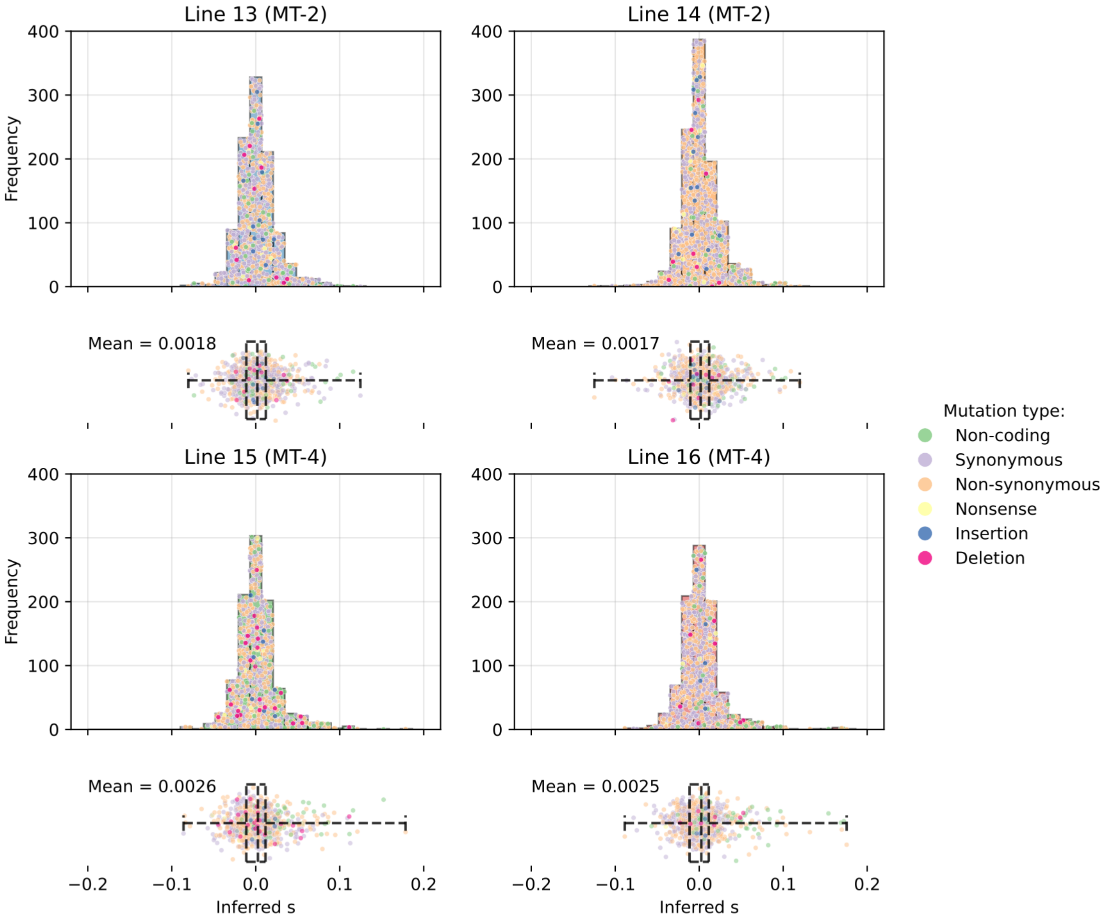


**SI6: DFEs of individual lines.** The distribution of fitness effects (DFE) inferred using the MPL method as well as a box plot of the same distribution, for each evolutionary line. The colour of each point corresponds to the mutation type. None of the distributions are significantly higher or lower than each other, and neither are both MT2 distributions compared to both MT4 distributions (Mann-Whitney U test, p-values $> 0.78$).

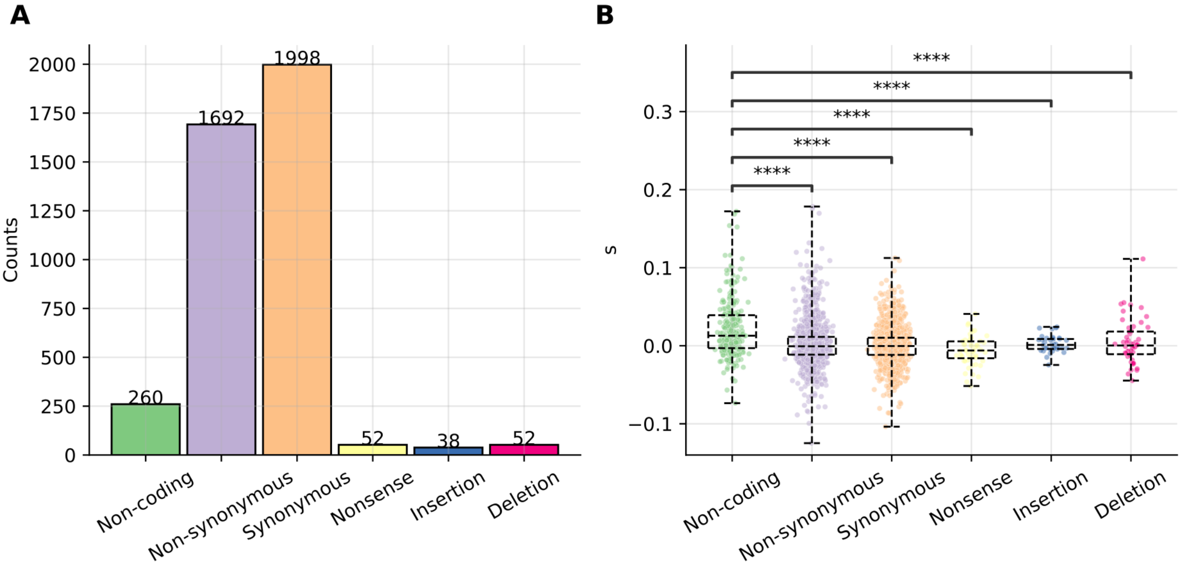


**SI7: Non-coding mutations.** A linear ANOVA was performed on all mutations observed in the long-term evolution experiment to investigate the effects of cell type (MT2 or MT4), line number, mutation type, and the number of parallel lines a mutation was observed in. The mutation type has significant associations with the estimated fitness effects (p-value $< 10^{-38}$) and in particular non-coding mutations are associated with significantly higher fitness effects than non-synonymous, synonymous, nonsense, insertion and deletion mutations as shown by Tukey’s post-hoc tests. **A)** Histogram of the total number of mutations of each type observed during the evolution experiment. **B)** Box plots of the selection coefficients of each mutation type, with significant differences from Tukey’s test shown. Significance levels are denoted by stars;

$$ns: 0.05 < p \leq 1, \; *: 0.01 < p \leq 0.05, \; **: 0.001 < p \leq 0.01, ***: 0.0001 < \mathrm{p} \leq 0.001, ****: \mathrm{p} \leq 0.0001$$

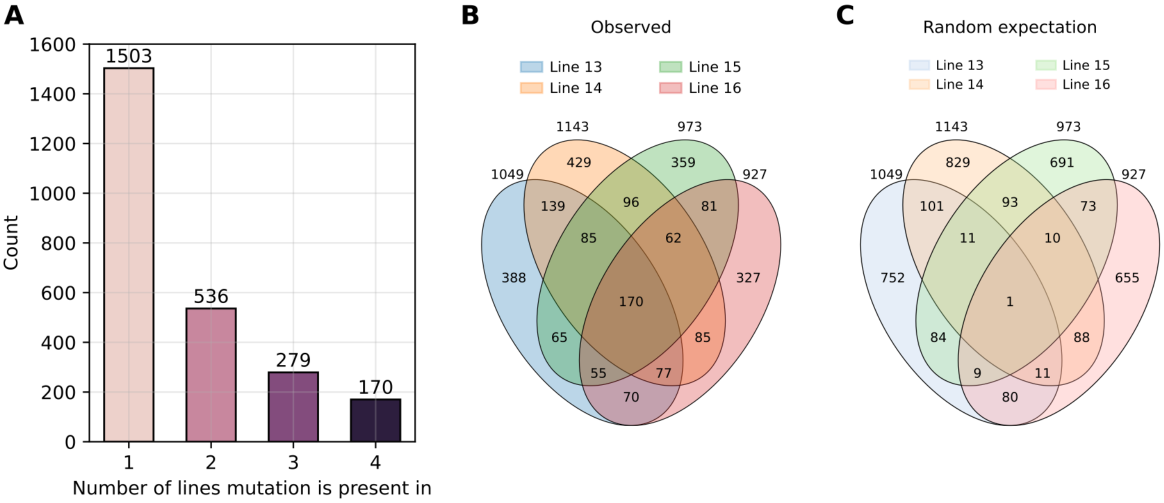


**SI8: Parallel mutations occur more frequently than expected by random chance. A)** Histogram of the number of mutations that were observed to occur in exactly 1, 2, 3 or 4 independent evolutionary lines during the long-term evolution experiment. **B)** Venn diagram showing the observed numbers of parallel mutations between all four evolutionary lines. **C)** Venn diagram showing the numbers of parallel mutations resulting from randomisation tests. Mutations were chosen at random along a genome of length 9665. For each line, the number of mutations chosen equalled the number of mutations that were actually observed in that line. Parallel mutations across different lines were then identified and counted. This was repeated 100,000 times and the average number in each intersection was calculated and rounded to the nearest integer. Only the positions were randomised and the type of mutation was ignored so this provides an upper bound for the number of expected parallel mutations. Comparing to the observed numbers of parallel mutations, this shows that parallel mutations occurred significantly more than expected by random chance.

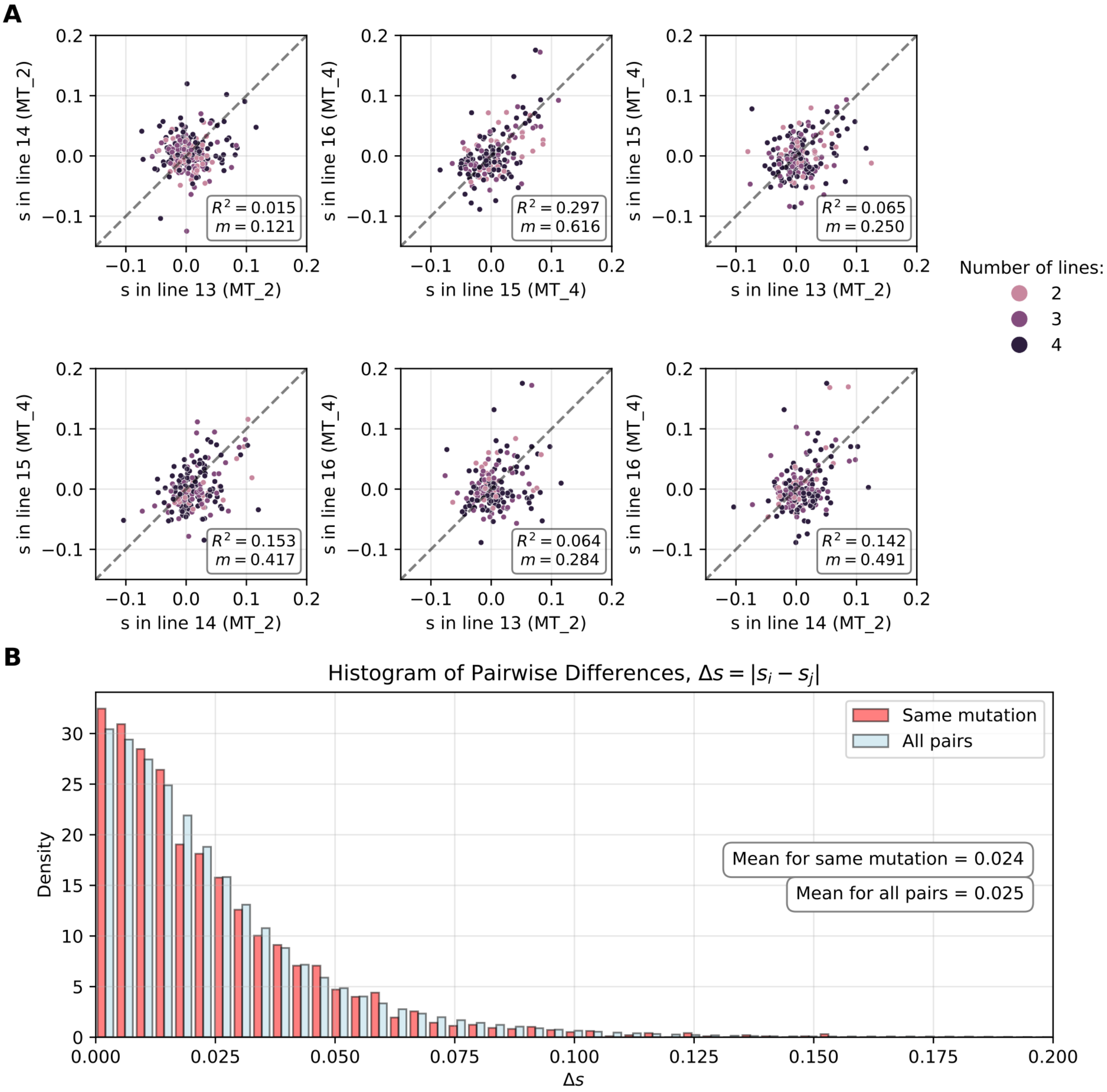


**SI9: Fitness estimates of parallel mutations. A)** Scatter plots and linear regressions of the inferred selection coefficients from the MPL method for the same mutations measured in two specific evolutionary lines. Here, we only consider mutations that reach at least 10% in the two evolutionary lines. The colours correspond to the total number of evolutionary lines the mutation is in. There is a good correlation between the inferred selection coefficients from the two MT4 lines ($R^2 = 0.3$), a significant correlation from pairs of lines with one MT2 line and one MT4 line ($R^2 > 0.05$), and a very weak correlation between the two MT2 lines ($R^2 > 0.01$). Changing the sampling depth doesn’t significantly increase these correlations. **B)** Histogram of the full $\Delta s$ distribution (blue), defined as the distribution of all possible pairs $|s_i - s_j|$. This is compared to the $\Delta s$ distribution for only parallel mutations (the absolute differences of pairs of selection coefficients for the same mutations observed in two different lines) (red). The distribution for parallel mutations is skewed to smaller $\Delta s$ values. A randomisation test was performed on the data by shuffling the selection coefficients for

each mutation and then taking the same subset of parallel mutations and comparing the means of the two $\Delta s$ distributions. 1000 such tests were done. We find that the mean of the parallel mutations is significantly lower than the mean of the whole distribution (p-value $= 0.006$) so parallel mutations have inferred selection coefficients that are significantly closer together than random pairs.

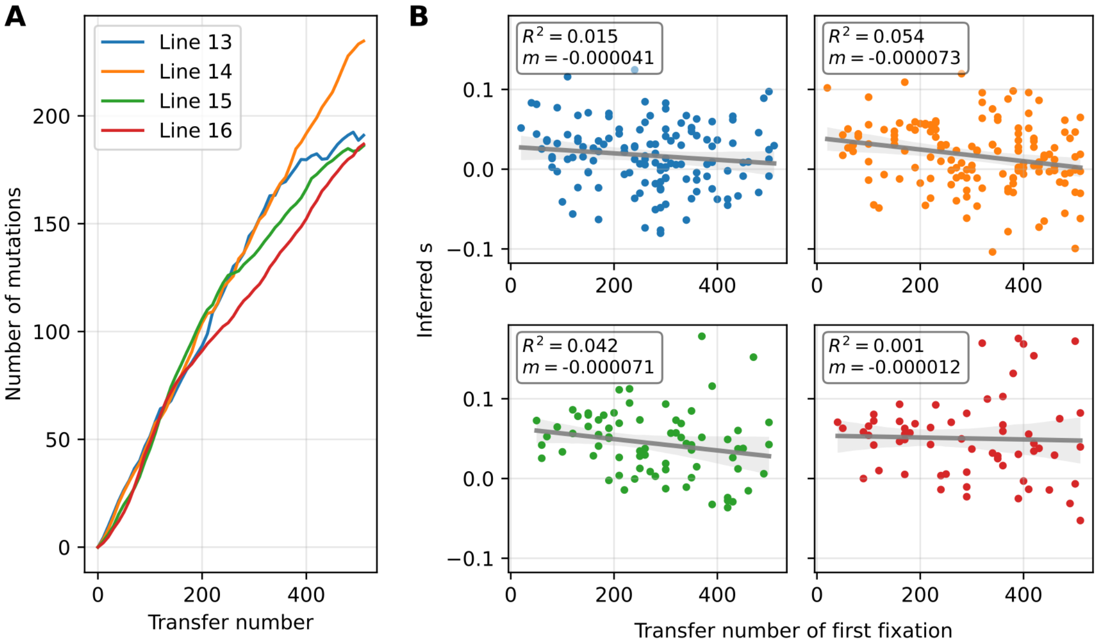



**SI10: Mutations continuously accumulating at a constant rate and weak support for diminishing returns of adaptation. A)** Average number of mutations per genome at each sequenced transfer. This was calculated by the sum of mutant frequencies in that line in that sample. The mutations continually accumulate at an approximately constant rate in all four evolutionary lines. **B)** Scatter plot of the inferred selection coefficient of mutations that fix (defined as reaching a frequency $> 99\%$) in each line against the transfer in which they first reach fixation. There were 130, 145, 73 and 62 mutations that fix in lines 13, 14, 15 and 16 respectively, all of which were substitutions except 3 deletions in line 15. A linear regression was done in each line, and had a negative slope in all lines, suggesting decreasing fitness gains of the fixed mutations over the duration of the experiment, although the $R^2$ values are small. Diminishing returns has been observed in previous work on the same dataset (Bertels et al. 2019; Movasati et al. 2026). Processes that can conflict with diminishing returns include linkage disequilibrium and clonal interference which can cause mutations with high fitnesses to not fix until later transfers or at all, and mutations with lower fitnesses to fix earlier. In particular, the highest fitness mutations in MT4 (those with $s > 0.15$) all fix after transfer 300.

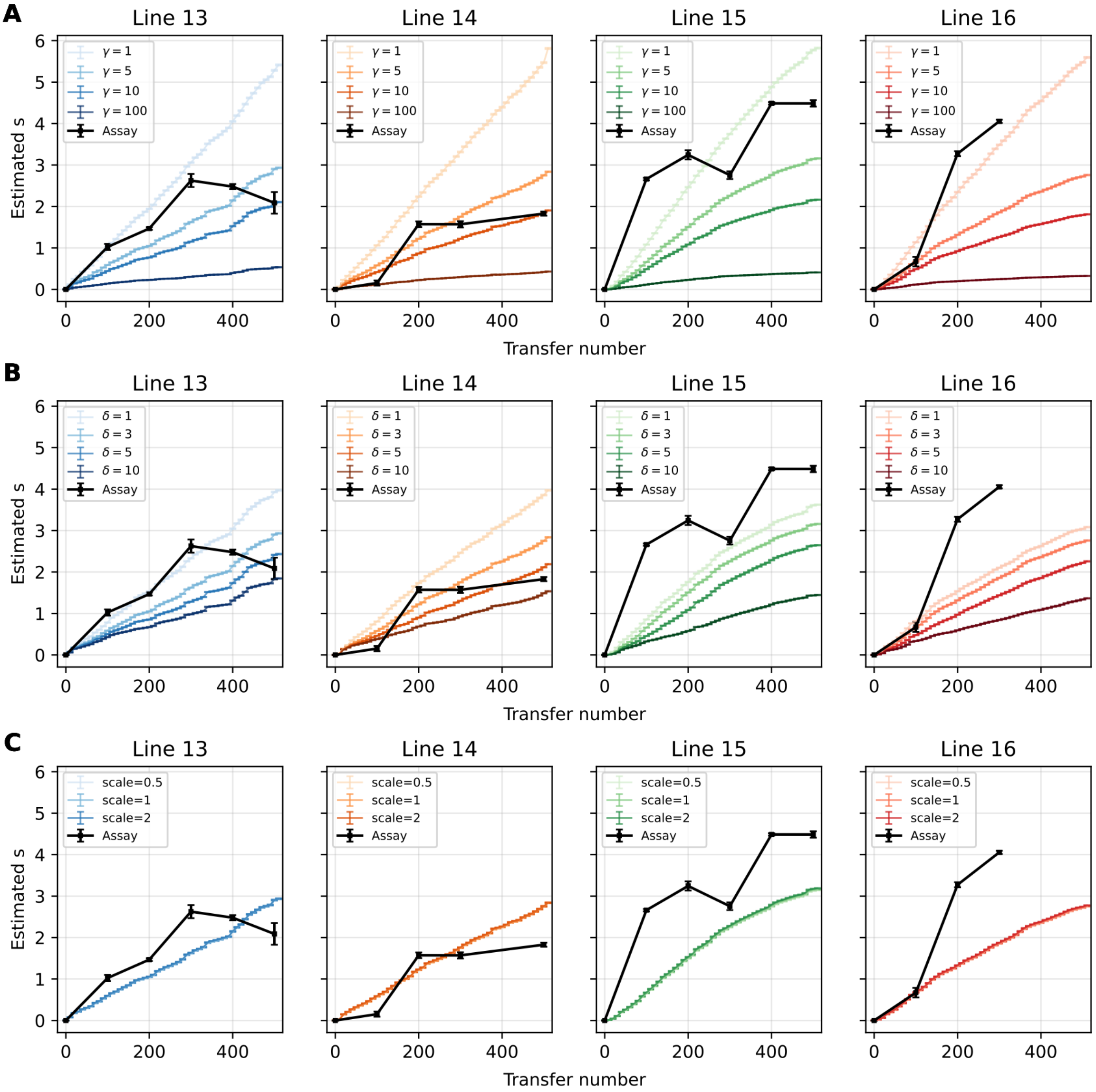


**SI11: Sensitivity testing for the MPL parameters.** The MPL analysis to estimate mutational fitness effects from the long-term evolution experiment was repeated, changing each of the MPL parameters used in turn. The population fitnesses estimates over the experiment were calculated in the same way and compared to population fitness estimates from competition assays done every 100 transfers. The MPL population fitness estimates and estimated standard deviations for different MPL parameters are shown with coloured lines, and the population fitness estimates from competition assays are shown with black lines. **A)** Changing the regularisation parameter, $\gamma$. The population fitness estimates are fairly sensitive to the regularisation parameter. Increasing the regularisation parameter should initially reduce noise, but then simply decreases the overall magnitudes of estimates. This was explored by calculating the correlation of selection coefficient estimates for the same mutations using different $\gamma$. For values of $\gamma$ greater than or equal to 5, the correlations were all very high implying that noise is sufficiently reduced by $\gamma = 5$, and higher values only decrease the magnitudes unnecessarily. **B)** Changing the window size for estimating

the covariance matrix, $\delta$. The population fitness estimates are somewhat sensitive to the window size parameters, and increasing $\delta$ decreases the population fitness estimates. **C)** Changing the mutation rate scale. The scale means we multiply all mutation rates estimated in (Zanini et al. 2016) by that scale. The population fitness estimates are very robust to different mutation rates.

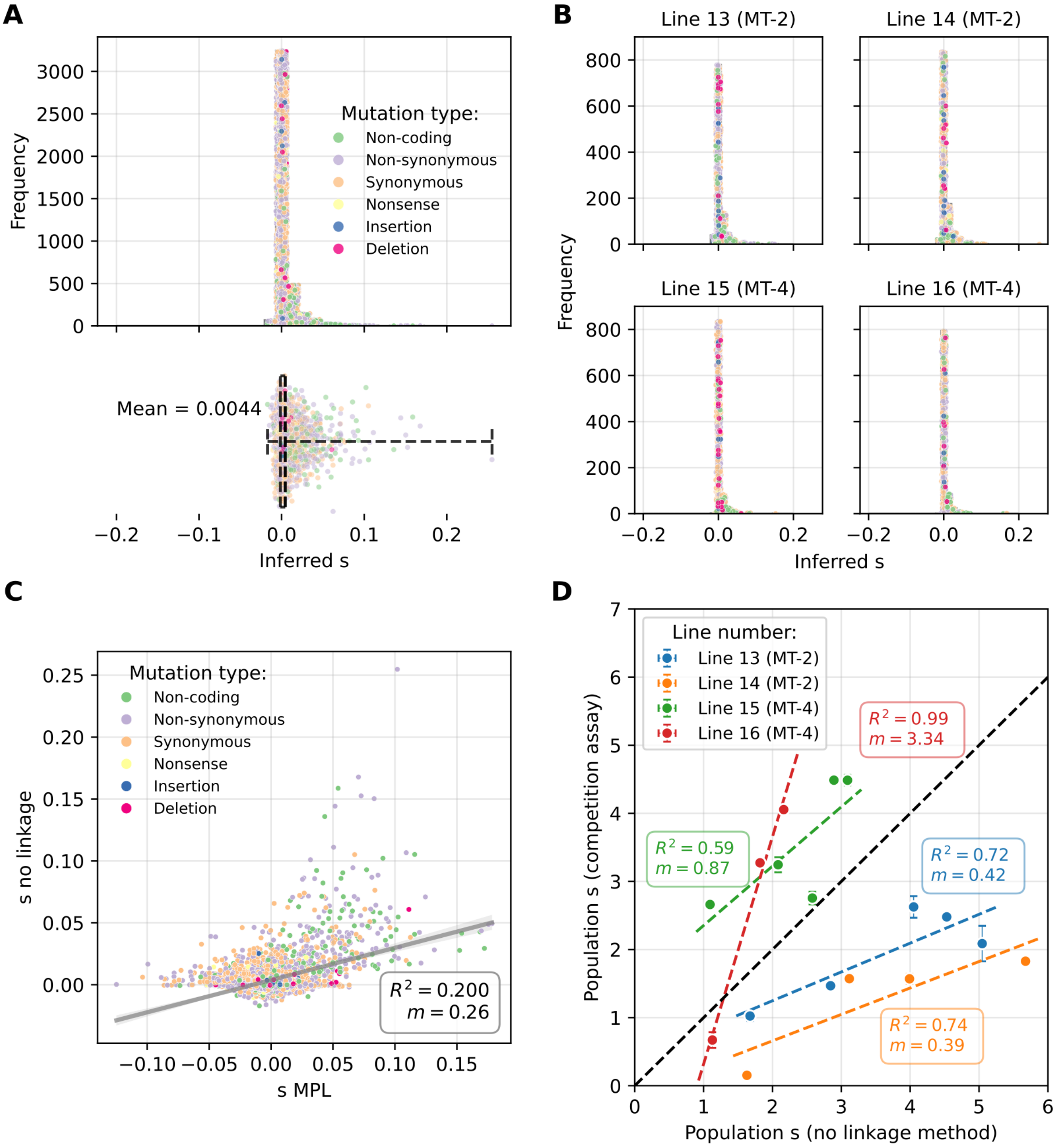


**SI12: Results from the ‘no linkage’ method. A)** Combined distribution of fitness effects (DFE) from the ‘no linkage’ method for all mutations across all four lines, as well as a box plot of the same distribution. The colour of each point corresponds to the mutation type. **B)** Individual DFEs for each of the four evolutionary lines, as well as box plots similarly to A). All pairs of distirbutions are significantly different to each other (p-values $< 0.05$) when performing a Mann-Whitney U test except for both MT3

distributions (p-value $= 0.67$). **C)** Scatter plot of the inferred selection coefficient from the ‘no linkage’ method against the inferred selection coefficient from the MPL method for all mutations observed in all four evolutionary lines. A linear regression is displayed, showing some correlation ($R^2 = 0.2$). The estimates from the ‘no linkage’ method are much more likely to be positive, but with smaller magnitudes than the estimates from the MPL method. **D)** Population fitness estimated from the competition assays against the population fitness inferred from the ‘no linkage’ method, with a linear regression performed on each evolutionary line individually. When combined, the overall $R^2$ value is 0.004 and the RMSE is 1.83.

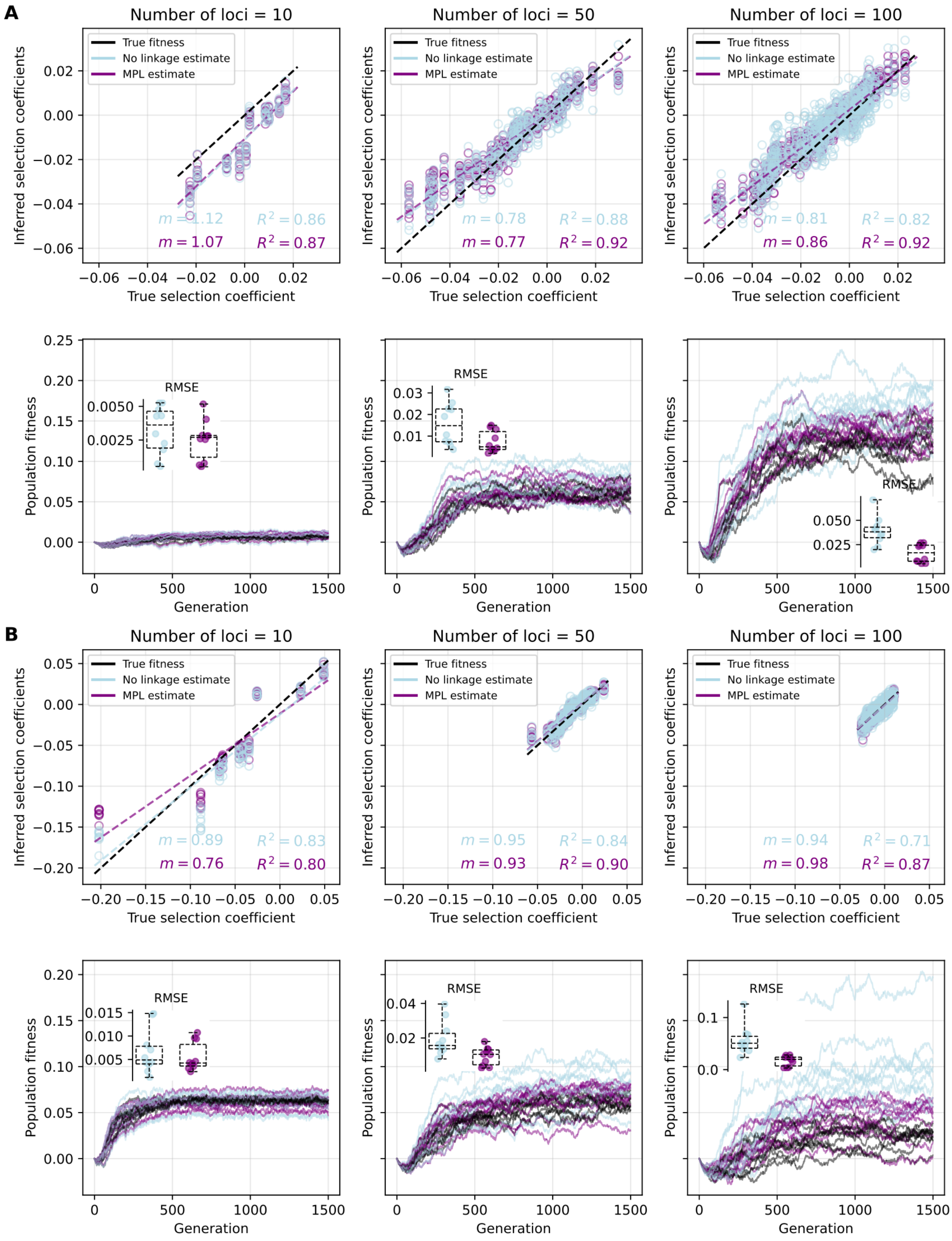

**SI13: Simulations show that increasing the number of loci can cause overestimation of the population fitness when not considering linkage.** Simulations of an evolution experiment were done assuming Wright-Fisher dynamics, and then both the MPL and ‘no linkage’ methods were applied to estimate the selection coefficient of each mutation, and also the overall population fitness, as with the HIV LTEE above. The simulation assumed a population of 1000 binary genomes, with mutation fitnesses drawn at random from an asymmetric Gaussian distribution. 10 simulations were done for each parameter set. Results from the MPL method are shown in purple, and results from the ‘no linkage’ method are shown in blue. True values are shown in black. We explored how changing the number of loci on each genome affects the results.

The number of loci is taken to be 10 (left column), 50 (middle column) and 100 (right column). **A)** Selection coefficients are drawn from the same distribution. **B)** Selection coefficients (typical magnitude $s$) are decreased as the number of loci, $L$, increases in order to keep $sL$ approximately constant. **A),B)** Upper rows show scatter plots of inferred selection coefficients against true selection coefficients, with the gradient, $m$ and $R^2$ value from a linear regression on all simulations combined shown. The lower rows show the population fitness estimates over the evolution experiment for each simulation. Inset on the lower rows are box plots of the RMSE in population fitness over each simulation. In both scenarios, the $R^2$ value between inferred and true selection coefficients decreases substantially for the ‘no linkage’ method, and less for the MPL method as the number of loci is increased. Since this also occurs when keeping $sL$ constant, (B), this effect is not just due to larger fitnesses resulting from longer genomes. The RMSE also is much lower for the MPL method and in particular the ‘no linkage’ method tends to overestimate the population fitness.

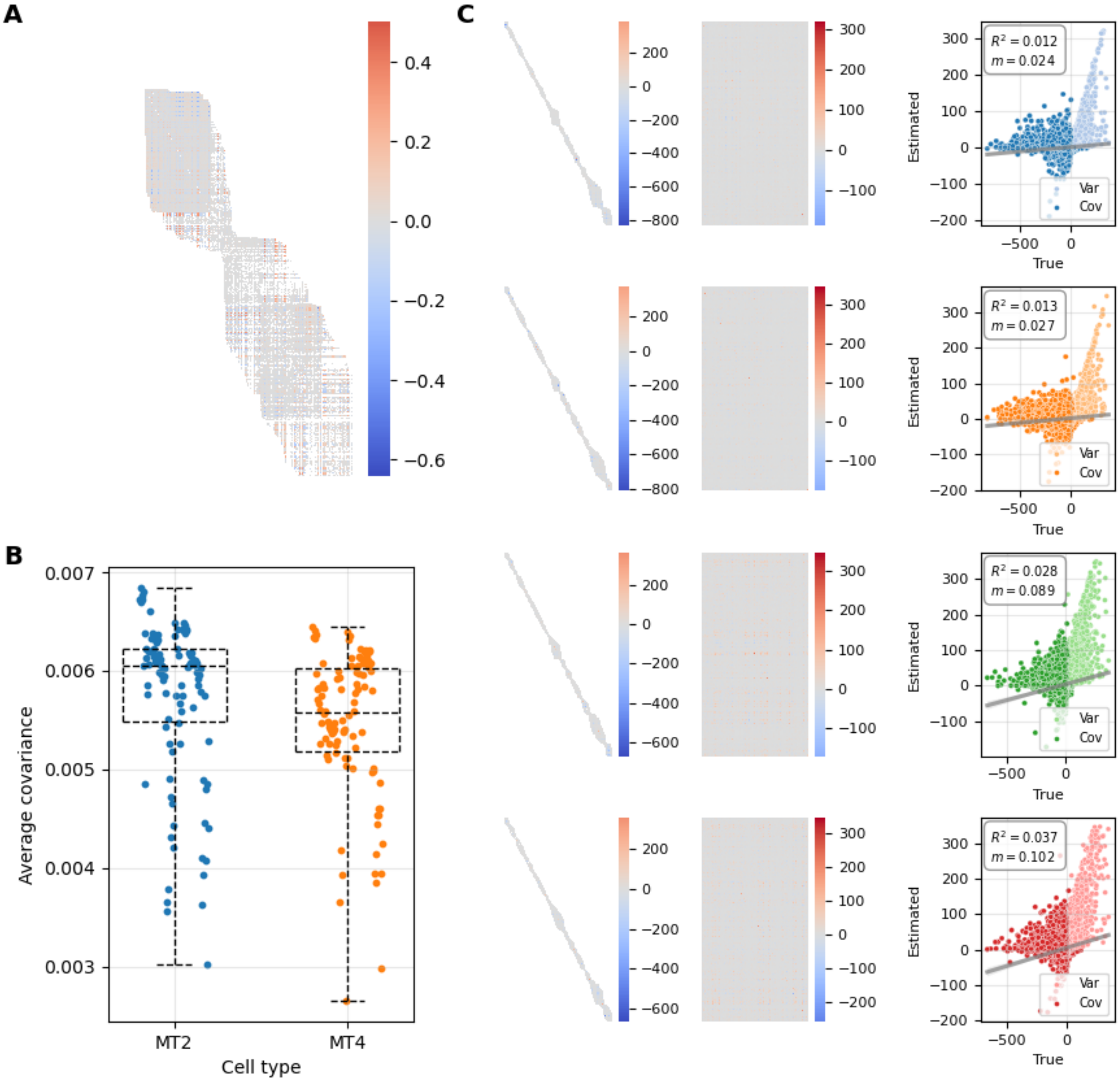



**SI14: True covariance and correlation to estimated covariance.** Not that here, only substitution mutations were used in the analysis, not insertions or deletions. The true covariance was found by counting co-occuring mutations from the short-read Illumnia sequencing data. **A)** Heatmap showing the true covariance in one sample (line 13, transfer 10) for the first 1000 base pairs so that the detail can be seen. The colours correpond to the covariance as displayed on the colourbar, and white represents no data. The width of the band with data is around 250 base pairs, which is the maximum length of the individual reads. There is a gap of around 150 base pairs at the very start and very end of the genome which are the primer binding sites for the first and last amplicons so cannot be sequenced. There are also ‘bulbs’ of around 500 base pairs at each end of the genome, which are likely due to reads from the long terminal repeats

(LTRs) being mapped onto the opposite end since these regions are identical. **B)** Box plots of the average true covariance magnitudes (the absolute values of all non-diagonal terms of the covariance matrix) in each sample for the two cell types; MT2 (lines 13 and 14) and MT4 (lines 15 and 16). Performing a paired t-test shows that MT2 samples have significantly higher covariance values (p-value $= 0.000008$). **C)** Heatmaps of the partial true (left column) and estimated (middle column) integrated covariance matrices over all 51 samples for each of the evolutionary lines. Scatter plots of the estimated against true integrated covariance for each pair of mutations for which there is true covariance information. Linear regressions were done which show very weak correlation ($0.01 < R^2 < 0.05$). In particular, the non-diagonal terms often have negative true covariance (mutations occur less often on the same genome than random) whereas the estimated covariance is often positive. A high resolution version of this figure can be found on https://doi.org/10.5281/zenodo.24590954.

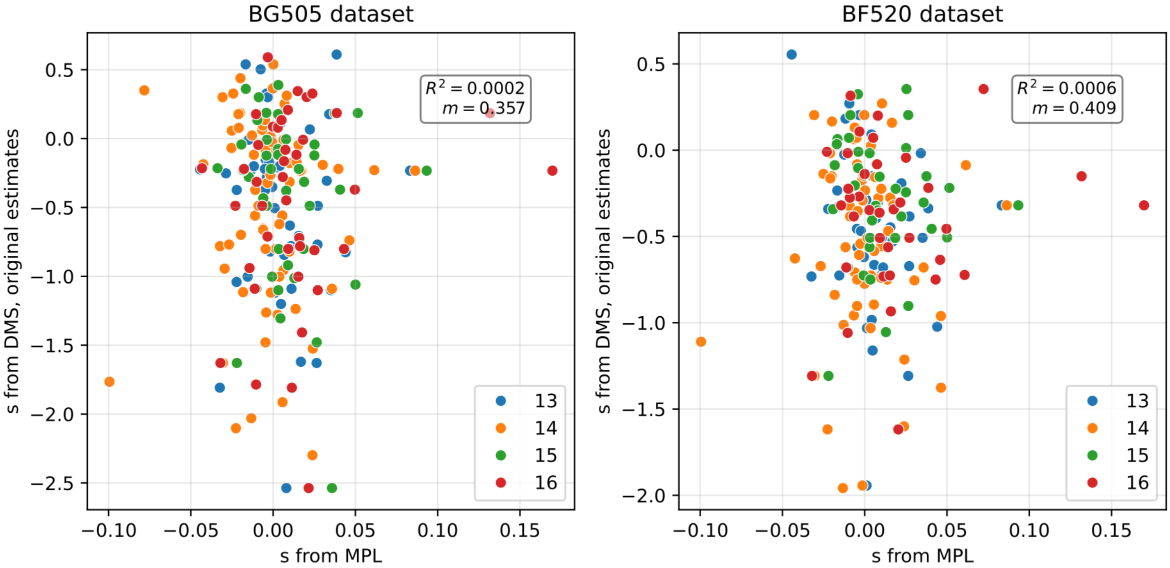


**SI15: No correlation of MPL fitness estimates with fitness estimates from original deep mutational scanning datasets.** Scatter plot of estimated selection coefficients for mutations using the original deep mutational scanning (DMS) method against that using the MPL method on the LTEE. Points are coloured according to which evolutionary line of the LTEE the mutation appeared in. The $R^2$ value and gradient, $m$ from a linear regression are shown. Results for the BG505 dataset are shown in the left column, and results for the BF520 dataset are shown in the right column.
